# Pollinators, unlike predators, forage at saturation which stabilizes mutualisms but destabilizes antagonisms

**DOI:** 10.64898/2026.12.15.774380

**Authors:** Sabine Dritz, Ian Breckheimer, Mark Novak, Berry Brosi, Fernanda S. Valdovinos

## Abstract

A foundational assumption of consumer-resource theory is that consumers forage faster when their resources are more abundant; this is encapsulated by functional responses that saturate at very high resource density. While this assumption is supported empirically for antagonistic consumers, it may not extend to mutualistic consumers. Here, we performed a large observational study to characterize the functional response of per-bumble bee foraging rates with respect to flower density at two spatial scales: within flower patches and across foraging paths. At both scales, we found that foraging rates saturate at very low flower densities, such that, unlike most predators, bumble bees forage at near-maximum rates across natural flower densities. Saturation likely occurs because mutualistic resources attract, rather than evade, their consumers. This hypothesis was reinforced by population models showing that when saturation occurs at low resource density, the resilience of stable coexistence among consumers and resources improves for mutualisms and diminishes for antagonisms. These results provide empirical evidence for the saturation that population models have long invoked to stabilize mutualisms and challenge an assumption inherited from antagonistic consumers.

**Significance Statement:** While much of ecological theory was developed to describe antagonistic predator-prey interactions, it is routinely applied to mutualistic interactions such as pollination. One assumption carried over is that consumers forage faster when their resources are more abundant. We found that, unlike most predators, wild bumble bees forage at near-maximum rates even when flowers are sparse, likely because flowers attract pollinators whereas prey evade predators. In population models, consumers foraging at their maximum rate when resources are scarce stabilizes mutualistic systems but destabilizes antagonistic systems. Therefore, consumers in nature forage in the regime that best stabilizes their interaction: near their maximum rate for mutualisms and well below it for antagonisms.

## Introduction

Theoretical development in ecology has historically stemmed from the assumption that interactions between organisms are fundamentally antagonistic^1,2^. However, today we appreciate that mutualisms are not only prominent in nature but critical to ecological processes^3,4^. In response, theory developed for antagonistic predator-prey interactions has been extended to mutualistic interactions through the generalization of both as consumer-resource interactions^5^. Like predators consume prey, mutualists consume resources (e.g., food, shelter, services) that are supplied by a partner species and ultimately affect their population growth^6,7^. In this study, we investigated whether foundational assumptions that have been tested for antagonistic consumers, are suitable for mutualistic consumers. Specifically, we tested whether mutualistic consumers forage faster when resources are more abundant across the range of resource densities found in nature.

Functional responses formalize this assumption by describing how per-consumer foraging rates vary with resource density^8,9^. In his seminal papers, Holling introduced several functional response types describing the relationship between foraging rate (*f*) and resource density (*R*) as linear^10^ or saturating^9,11^. Following Holling’s derivations, the shape of the relationship depends on the time a consumer spends handling (*h*) and searching for a resource; the latter being inversely related to its attack rate (*a*). Assuming a consumer can only process one resource at a time, if handling time is substantially smaller than search time, then the functional response will be linear, known as a Type I response^10^: *f*_*I*_(*R*) = *aR*. Changes in resource density will then produce analogous changes in foraging rate. However, if handling time is not substantially smaller than search time, then the functional response will be saturating; the simplest case is known as a Type II response: 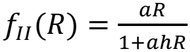. Handling time will then limit maximum foraging rate and, the smaller the search time, the lower the resource density needed to achieve this maximum rate. Overall, each functional response type serves as an alternative hypothesis for how per-consumer foraging rates vary with resource density.

Many functional responses have been empirically characterized for antagonistic consumers, most of which are Type II responses that saturate at high resource density^10,18,19^. However, the majority of these were measured in arenas across a manipulated gradient of prey density^18^. In nature, foraging rates are likely unsaturated, appearing as linear Type I responses, given that prey naturally occur at the lower end of manipulated gradients^20^. Very few functional responses have been empirically characterized for mutualistic consumers. For our focal system, pollination, studies have detected a saturating response between per-flower visitation rate and flower density^21,22^; however, this relationship only indirectly represents the behavior of pollinators driving it. Even fewer studies have focused on per-pollinator rates^23–26^. These studies found that per-pollinator foraging rate was independent of flower density^23,25^ and that per-pollinator nectar collection rate increased with nectar density^24^. Without substantial evidence to the contrary, it has been assumed that mutualistic consumers exhibit similar patterns of resource density dependence to antagonistic consumers^27^.

When incorporated into population models for mutualisms, Type I and II responses produce characteristic dynamics^12^. The first models of mutualisms, which were modified from Lotka-Volterra models of competition, assumed a linear Type I response^13,14^. These models produce a range of outcomes including coexistence, unbounded population growth, and extinction. The possibility for unbounded population growth led to the false conclusion that mutualisms are rarely feasible in nature^15^. Later models prohibited the case of unbounded population growth by assuming a saturating Type II response^16,17^. Many models have been developed to describe potential mechanisms for saturation (reviewed in^12^), all of which produce consistent qualitative dynamics: stable coexistence at high density and extinction thresholds at low density. Saturation therefore underpins stability in mutualism models which motivated our effort to search for its evidence in nature.

We conducted this study in a subalpine meadow exhibiting high spatial and temporal variation in flower density^28,29^ using *Bombus* spp. (bumble bee) workers which are both important pollinators and have long served as model organisms for foraging behavior^30,31^. Few studies have considered whether resource density dependence varies with spatial scale^32,33^. However, because flowers are patchily distributed, foraging rates may depend on search and handling times at two scales: within flower patches and across foraging paths^34–37^ (Fig. 1). The objectives of this study were (1) to empirically characterize the functional responses of per-bumble bee foraging rates with respect to flower density at the flower-patch and foraging-path scale, (2) to compare the saturation of these functional responses with those of antagonistic consumers at natural resource densities, and (3) to contrast the effect of these functional responses on the dynamics of mutualisms and antagonisms in population models. We found that per-bumble bee foraging rates are best described by Type II responses that saturate at very low flower density, such that, unlike most predators, bumble bees forage at near-maximum rates across natural flower densities. Further, we found that when foraging rates saturate at low, as opposed to high, resource density, stability improves for mutualisms and diminishes for antagonisms.

**Figure 1.**
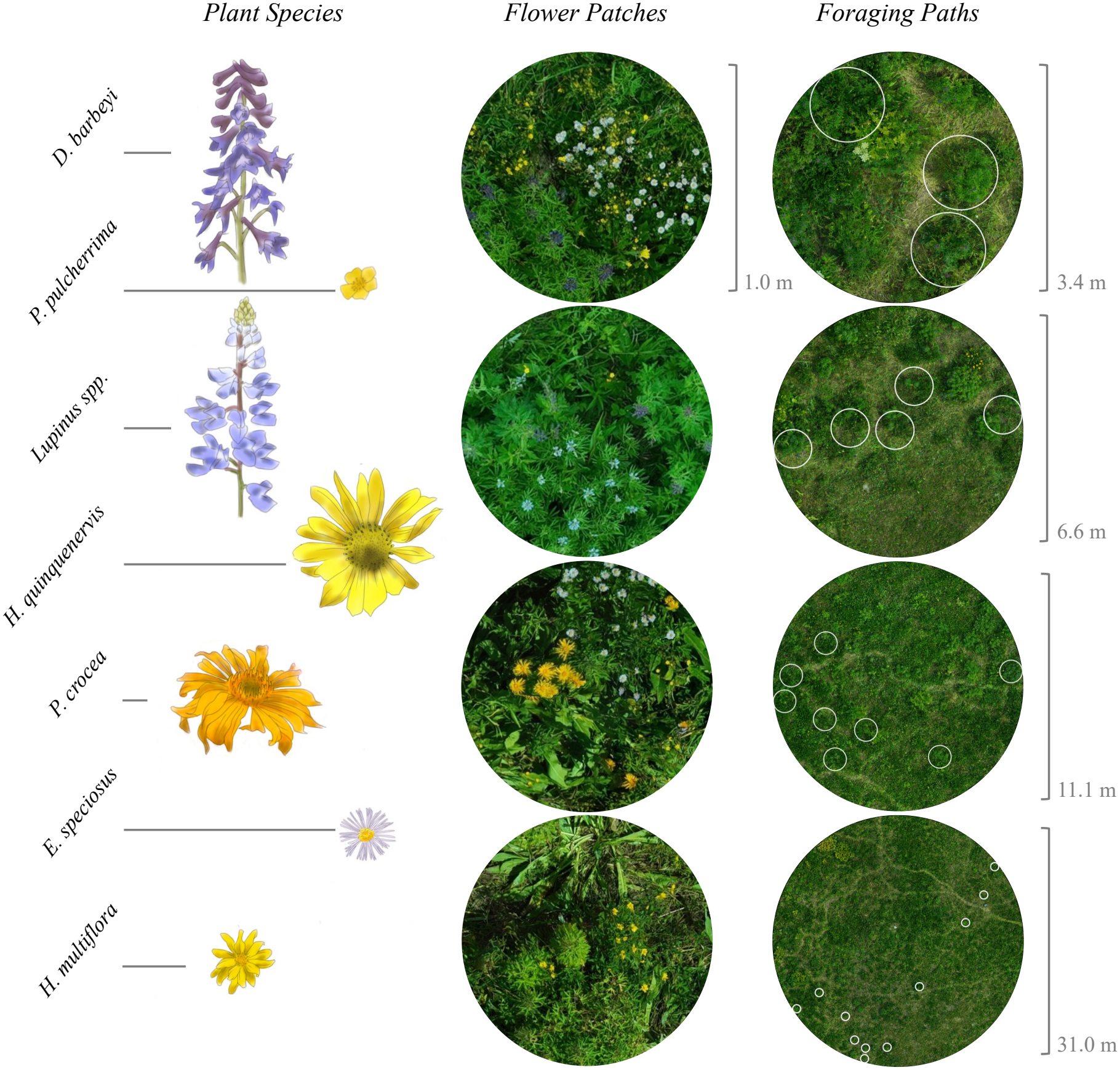
Examples of the different scales considered in this study: plant species, flower patches, and foraging paths. Each plant species, drawn to scale, is represented as smallest unit detectable in unmanned aerial vehicle images which is a flower for *P. pulcherrima* and an inflorescence for all other species. *D. barbeyi* and *Lupine* spp. inflorescences were rescaled to flowers for analysis and all remaining species, which are of the *Asteraceae* family meaning their inflorescences are capitula, were not rescaled. A flower patch is defined as a 1-meter diameter circle enclosing all flowers visited and a foraging path is defined as the smallest circle enclosing all flower patches visited. Plant drawings by Sabine Dritz.

## Results

### Characterizing the Functional Response

A saturating Type II model outperformed a linear Type I model strongly within flower patches (mean difference in expected log pointwise predictive density, Type II minus Type I, Δelpd = 2,822; within-sample SD = 61) and moderately across foraging paths (Δelpd = 326; SD = 172; SI Fig. 3), and this result was robust to uncertainty in flower density (across-sample SD = 56 and 80, respectively). The relative performances were also evident in comparisons of the observed and average posterior predicted flower visits (SI Fig. 3). We additionally fit a Type III model but found that it predicted very similar flower visits, and therefore had very similar performance, to the Type II model at the high attack rate values that both inferred; therefore, we subsequently only considered the simpler Type II model.

We found that the Type II responses were already saturated at the lowest observed flower densities (Fig. 2A). As a result, the posterior distributions of attack rate under the Type II model were extremely diffuse at the flower-patch scale and somewhat diffuse at the foraging-path scale (SI Fig. 4, SI Table 1). In contrast, the Type II model produced well-constrained posteriors for handling time at both spatial scales (SI Fig. 4, SI Table 1). Further, the relative handling times among plant species aligned with biological expectations: *H. quinquenervis* and *P. crocea* have large capitula and the largest estimated handling times, *E. speciosus* and *H. multiflora* have small capitula and intermediate estimated handling times, and *D. barbeyi, P. pulcherrima*, and *Lupinus* spp. have simple flowers and the smallest estimated handling times.

**Figure 2.**
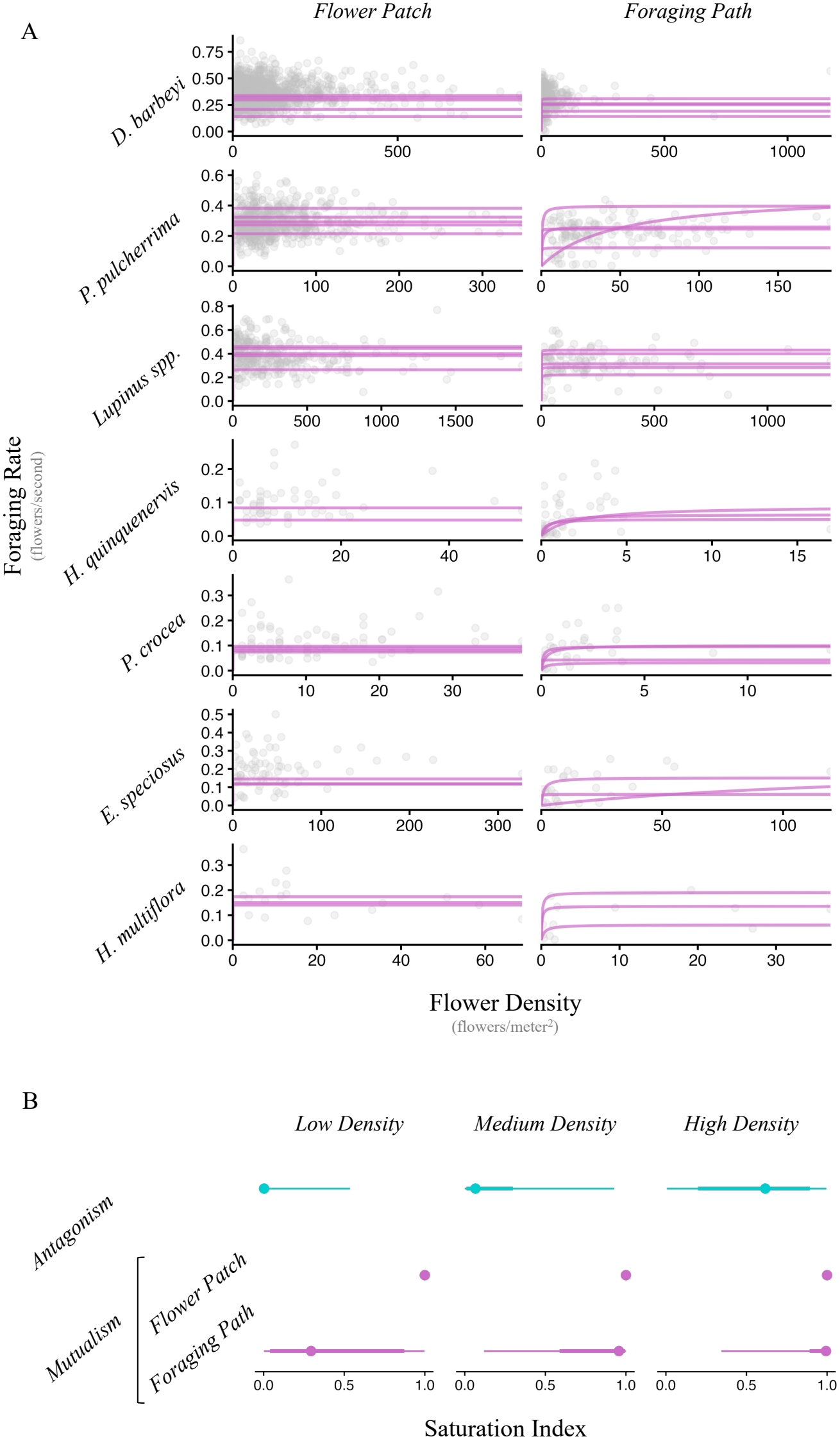
Type II functional responses of per-bumble bee foraging rates with respect to flower density for each bumble bee-plant species pair at the flower-patch and foraging-path scale (A) and the distribution of saturation indices for these mutualistic interactions and for antagonistic interactions in the literature^20^ (B). In panel A, grey points represent raw data, and magenta lines represent estimated foraging rates from the Type II model using median posterior estimates of attack rate and handling time. The functional responses of different bumble bee species foraging on the same plant species were plotted on the same graph but see SI Fig. 5 for the expanded matrix. In panel B, points represent the median, thick lines represent the interquartile range, and thin lines represent the extent of all saturation indices. The antagonistic distributions, which tend to be unsaturated, are colored teal, while the mutualistic distributions, which tend to be saturated, are colored magenta.

Only at the foraging-path scale did we find some evidence for unsaturated foraging rates at low flower density (Fig. 2). This exception likely reflects bumble bees sampling alternative flower patches and plant species. Specifically, bumble bees spent less than 10 seconds assessing flowers at 34.1% of flower patches visited; we classified these as “sampled” patches (as opposed to “selected” patches). Sampled patches were excluded from analysis at the flower-patch scale but retained at the foraging-path scale. Overall, 14.7% of bumble bees visited more than one plant species along their foraging path, however, this percentage decreased to 5.4% when sampled patches were excluded. This aligns with previous studies finding that while bumble bee workers primarily visit flowers of one plant species throughout their foraging path, known as constancy ^38,39^, they will occasionally sample alternative plant species to assess their value ^40,41^.

### Comparing Saturation Between Antagonistic and Mutualistic Consumers

The saturated foraging rates of bumble bees contrasted sharply with those of antagonistic consumers (Fig. 2B). At the flower-patch scale, all 28 plant-bumble bee interactions had saturation indices (the fraction of maximum foraging rate achieved at a given resource density; see Methods) near one at low, medium, and high flower densities (median 1 for all groups). This was true even when evaluated at the 10th posterior percentile of attack rate, a conservative lower bound given the diffuse attack rate posteriors (median 0.91, 0.97, 0.99, respectively, SI Fig. 6). In comparison, the 2,152 predator-prey interactions were largely unsaturated at low and medium prey densities (median 0.0028 and 0.066) and approached saturation only at high prey densities (median 0.62). At the foraging-path scale, the contrast was strong at medium and high flower densities (median 0.96 and 0.99) but weaker at low flower densities (median 0.29), where saturation indices spanned nearly the full range from zero to one, consistent with the unsaturated foraging rates at low flower density described above.

### Evaluating Population-Dynamic Consequences

A population model with a Type II response (Eq. 8-11) revealed that increasing attack rate—such that per-consumer foraging rates saturate at lower resource densities (Fig. 3A)— improves stability for mutualistic interactions and diminishes stability for antagonistic interactions. Specifically, for mutualisms, the stable equilibrium densities of consumers and resources increase monotonically (Fig 3B), while for antagonisms, the stable equilibrium densities of resources decrease monotonically, and consumers first increase and then decrease (Fig 3C). Further, when antagonistic consumers are obligate, increasing attack rate shifts the stable equilibrium to limit cycles irreversibly (Fig 3C) consistent with the destabilizing effect of saturation in the Rosenzweig-MacArthur model^42–44^.

**Figure 3.**
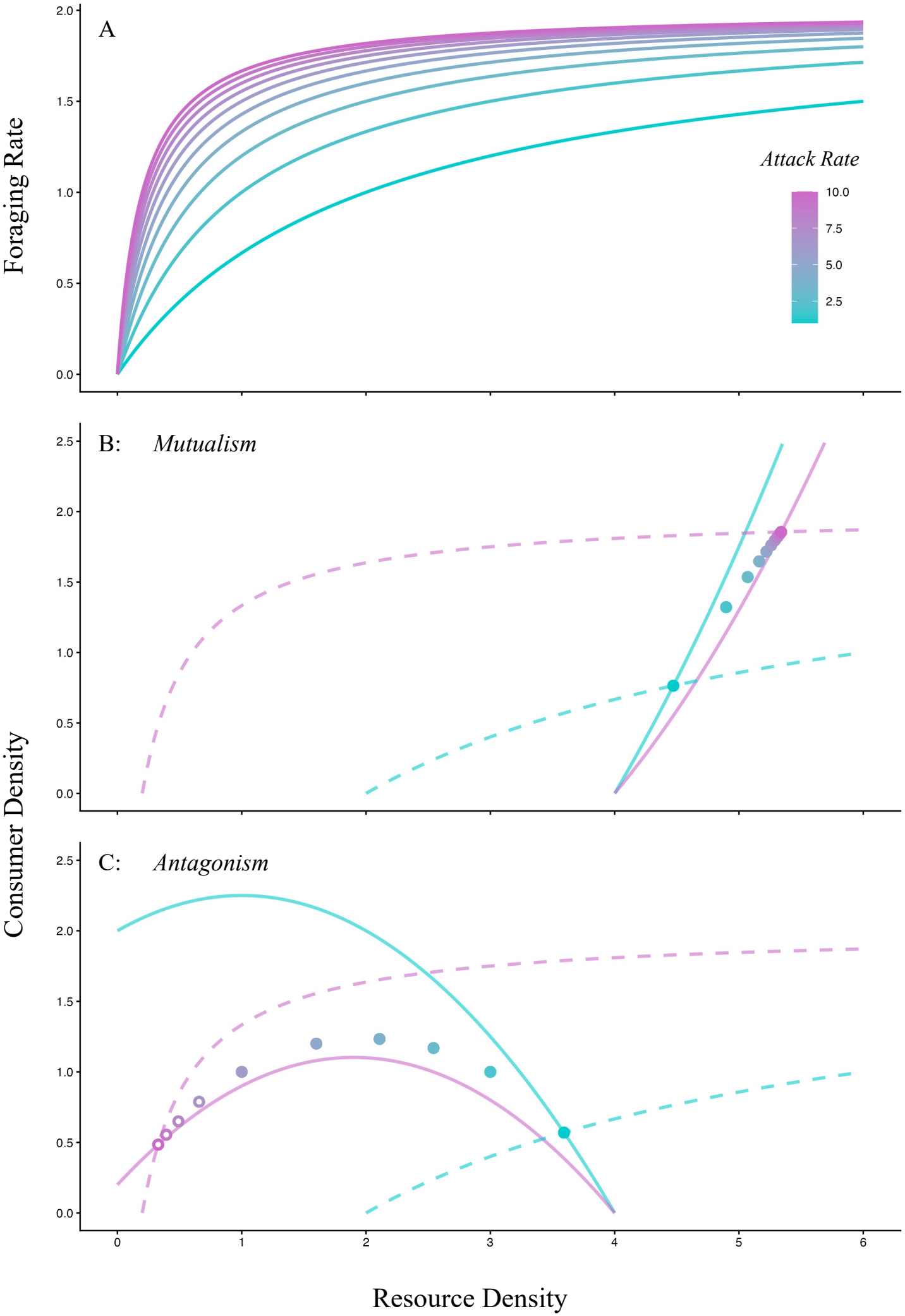
The effect of increasing attack rate on the Type II response (A) and, in consequence, the equilibria of population models in which the interaction is mutualistic (B) or antagonistic (C). Panels B and C are phase plane diagrams in which consumer nullclines are represented by dashed lines, resource nullclines are represented by solid lines, and equilibria are represented by points (filled when representing a stable fixed point, and empty when stable limit cycles occur). Nullclines are only plotted for attack rate values 1 (teal) and 10 (magenta) while equilibria are plotted for all attack rate values 1 through 10 (color gradient from teal to magenta). These diagrams demonstrate that increasing attack rate reduces the resource density at which foraging rate saturates in the Type II response (A), increases equilibrium densities of consumers and resources when the interaction is mutualistic (B), and decreases equilibrium density of resources while introducing limit cycles when the interaction is antagonistic (C). Parameters in this model include attack rate (*a*), handling time (*h*), conversion efficiency (*v*), intrinsic growth rate (*r*), and self-limitation (*s*); consumer parameters are subscripted *C* while resource parameters are subscripted *R*. Parameter values across all plots are: *h* = 0.5, *v*_*C*_ = 1, *v*_*R*_ = 1, *r*_*C*_ = −1, *r*_*R*_ = 2, *s*_*C*_ = 0.5, *s*_*R*_ = 0.5. These parameter values were selected to highlight different population-dynamic outcomes; however, these qualitative results are robust across a wide range of parameter values.

Like most population models, additional dynamics can occur depending on the rates of intrinsic growth and strength of self-limitation (SI Fig. 7). In some cases, a nontrivial saddle equilibrium is also present; nontrivial meaning that both consumers and resources have nonzero density. For mutualisms, saddles occur when consumers are obligate and represent a low-density extinction threshold for consumers. As attack rate increases, the saddle densities of consumers and resources decrease, enlarging the basin of attraction of the high-density equilibrium, which further improves stability (SI Fig. 7C). For antagonisms, saddles represent a threshold separating a low- and high-density equilibria. As attack rate increases, the saddle densities of consumers and resource increase, shrinking the basin of attraction of the high-density equilibrium, which further diminishes stability (SI Fig. 7F, G). Finally, in some cases, no nontrivial equilibria are present. This can occur when mutualistic consumers are obligate and antagonistic consumers are facultative. As attack rate increases, mutualistic systems that do not include a nontrivial equilibrium can gain one (SI Fig. 7C) while antagonistic systems that do include a nontrivial equilibrium can lose it (SI Fig. 7G). In general, increasing attack rate for mutualisms expands the range of conditions under which consumers and resources coexist, making these systems more resilient to density perturbations. The opposite is true for antagonisms.

## Discussion

Contrary to assumptions from antagonistic consumers^45–47^, per-bumble bee foraging rates were saturated across most observed flower densities (Fig. 2). This contrast may be explained by a fundamental difference between mutualisms and antagonisms: mutualistic resources incur benefits, rather than losses, from their consumers. In consequence, flowers have evolved traits to attract pollinators, reducing their search times^49^, whereas prey have evolved traits to evade predators, increasing their search times^48^. Smaller search times allow mutualistic consumers to achieve their maximum foraging rates at low resource densities. This hypothesis was reinforced by population models showing that when foraging rates saturate at low, as opposed to high, resource densities, the resilience of stable coexistence improves for mutualisms and diminishes for antagonisms. In other words, the empirically observed functional responses for mutualistic and antagonistic consumers are also those that best maintain coexistence in their respective population models. Altogether, this suggests that saturation is a characteristic property of foraging that separates mutualisms and antagonisms.

Finding empirical evidence for saturation reinforces the theory that saturation underpins stability in mutualistic interactions. The saturation we observed is supported by previous observations of bumble bee foraging rates^23,25^ as well as general understanding of their foraging behavior. Among pollinators, bumble bees are particularly efficient at searching both for flowers within a flower patch^50–52^ and flower patches within a foraging path^53–55^. This efficiency is further improved by demonstrating high utilization at low flower density and high selectivity at high flower density^23,56,57^. Altogether, this suggests that bumble bee foraging rates are resilient to variation in flower density. A natural next step is to investigate whether the quantity of nectar and pollen resources exchanged per interaction, the true currency for population growth, is itself flower-density dependent. Exploring this in future research will strengthen the connection between resilience in bumble bee foraging rates and resilience in plant and bumble bee populations.

Longer search times at the foraging-path scale, resulting from flower-patch sampling, produced some instances of unsaturated foraging rates (Fig. 2). Should this trend continue, search time may be even more rate limiting at larger spatial scales. Bumble bee workers forage several hundred meters, if not several kilometers, from their nest^58,59^. At that scale, bumble bees may spend significant time searching for wildflower meadows among other landscape types, such as forests, rivers, and roads^60^. Alternatively, at the spatial scales considered in this study, search time may be more rate limiting in landscapes exhibiting lower flower densities. For instance, bumble bees foraging in urban, agricultural, or forested landscapes will likely encounter fewer flower patches and spend more time navigating complex environments between them than in wildflower meadows^61,62^. Future research should continue to explore the spatial scales and landscapes in which foraging rates are unsaturated given that this will reveal where mutualisms may lose the stability that saturation provides.

Saturation has been invoked to address the long asked question of how mutualisms feasibly exist in nature^12,15,63–65^. Our results show that real mutualistic consumers forage at such extreme saturation that when reflected in population models, mutualisms are not only feasible but resilient to variation in consumer and resource densities. This both challenges the assumption inherited from antagonistic consumers and suggests a general principle separating mutualisms and antagonisms: resources that benefit from consumption should saturate their consumer’s foraging rate. We hope that this empirical complement to theoretical development for mutualisms will catalyze an ongoing feedback between data and theory to advance our understanding of mutualistic interactions in nature^4^.

## Methods

### Empirical Data Collection

We performed a large observational study of wild bumble bees over two summers in a subalpine meadow at the Rocky Mountain Biological Laboratory in Crested Butte, Colorado. We collected foraging data between mid-June and mid-August during the six weeks that bumble bee workers were most active in the summers of 2024 and 2025. We primarily encountered six bumble bee species: *B. appositus, B. bifarius, B. californicus, B. flavifrons, B. nevadensis*, and *B. occidentalis* visiting flowers of seven plant species: *Delphinium barbeyi, Erigeron speciosus, Helianthella quinquenervis, Heliomeris multiflora, Lupinus* spp., *Potentilla pulcherrima*, and *Pyrrocoma crocea*. Upon encountering a bumble bee in our survey meadow, we began measuring its foraging rate at each flower patch visited and cumulatively along its foraging path. Bumble bee movement between flower patches was marked by an exploratory flight generally covering distances greater than or equal to one meter (SI Fig. 9). When an exploratory flight was not taken, we defined patches as foraging locations separated by one meter or a switch in which plant species was visited. Prior to analysis at the flower-patch scale, we removed sampled flower patches for which bumble bees’ residence time was less than ten seconds. Doing so removed extreme high outliers in foraging rate. At the foraging-path scale we included all sampled and selected flower patches for analysis.

We collected data on flower density every other sampling day by executing a UAV mission to capture high resolution images of the meadow (see SI Appendix A). These images were stitched together to produce a continuous orthomosaic from which we extracted flower-patch and foraging-path images. All plant species in the study other than *H. quinquenervis* and *H. multiflora* grow in clearly defined patches which generally fall within a one-meter diameter circle. Therefore, for flower patches, we extracted one-meter diameter circular subsets of the orthomosaic; the center of each patch was recorded in the field with a ten-centimeter accuracy Trimble GPS. For foraging paths, we extracted the smallest circular subset of the orthomosaic enclosing all flower patches visited (Fig. 1). We also measured ground-truth density at three to six representative flower patches each sampling day by counting flowers of *P. pulcherrima, D. barbeyi*, and *Lupine* spp. and inflorescences with at least one accessible stigma of *D. barbeyi*, and *Lupine* spp., *Erigeron speciosus, Helianthella quinquenervis, Heliomeris multiflora*, and *Pyrrocoma crocea*. Flower density was calculated as the number of flowers for *P. pulcherrima, D. barbeyi*, and *Lupine* spp., and as the number of inflorescences for *Erigeron speciosus, Helianthella quinquenervis, Heliomeris multiflora*, and *Pyrrocoma crocea*, per circular flower-patch or foraging-path area (see SI Fig. 8 for distribution of observed flower densities).

### Flower Density Models

We used a convolutional neural network (CNN) to estimate the flower density of each plant species in flower-patch and foraging-path images. To do so, we annotated 1,617 flower-patch images (see SI Appendix A). Specifically, we labeled every flower of *P. pulcherrima* and inflorescence of all other plant species which were the smallest detectible units. We then split the annotated images into training, validating, and testing datasets while maintaining good representation of all classes in each set. Next, we trained an Ultralytics You Only Look Once (YOLO) v11 segmentation CNN^66^ and selected the top model based on its mAP50 performance in the validation dataset (see SI Appendix A). Prior to analysis, we removed flower patches and foraging paths for which the plant species being visited was not detected in images (1.7% and 0.1%, respectively).

The performance of our CNN was equivalent or improved compared to CNN’s identifying flowers in similar environments^67–71^. Relative to the other plant species, the CNN was lowest performing for *H. quinquenervis, D. barbeyi*, and *H. multiflora* (SI Table A2). Flowers of *H. quinquenervis* were damaged during both sample years due to either frost^72^ or parasitic flies^73^. Dark purple, low-contrast inflorescences of *D. barbeyi* were difficult to detect against the background, and flower density within *D. barbeyi* inflorescences became increasingly sparse as the season progressed. *H. multiflora* is relatively late-blooming and therefore had the fewest instances in the training dataset.

We developed a Bayesian hierarchical negative binomial model to relate observed flower (or inflorescence) density in ground-truth flower patches (*O*) to CNN estimated flower (or inflorescence) density in flower-patch images (*E*) using a log link (Eq. 1).

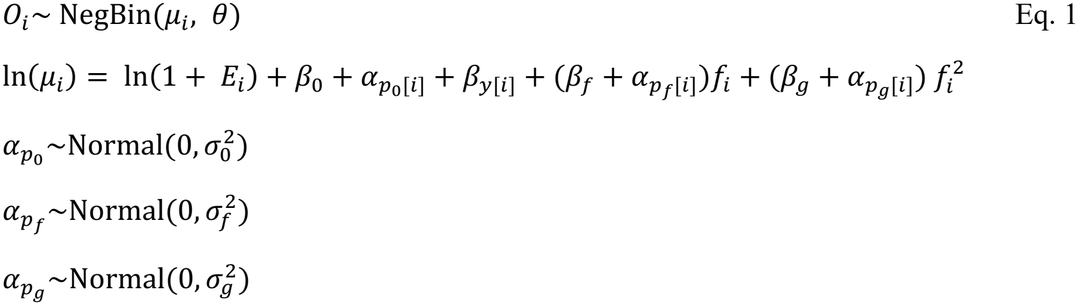

This model was fit to observed density measured for 288 flower patches. Among these, *Delphinium barbeyi* was present in 158 patches, *Erigeron speciosus* in 70 patches, *Helianthella quinquenervis* in 44 patches, *Heliomeris multiflora* in 20 patches, *Lupinus* spp. in 72 patches, *Potentilla pulcherrima* in 226 patches, and *Pyrrocoma crocea* in 23 patches. This and all following statistical models were fit using the *brm* function from the brms package (version 2.23.0)^74^ in R (version 4.2.2).

For *D. barbeyi* and *Lupinus* spp., we also developed a Bayesian hierarchical negative binomial model to relate observed flower density (*R*) to observed inflorescence density (*O*) in the ground-truth patches using a log link (Eq. 2).

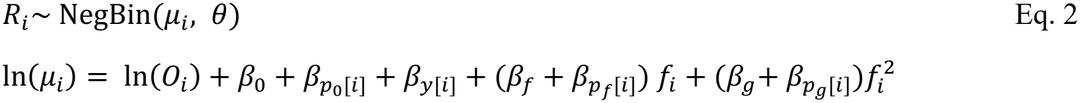

For the first model (Eq. 1), we modeled observed density as the response and included CNN estimated density as a log-offset which constrains its coefficient to one. Similarly, for the second model (Eq. 2), we modeled observed flower density as the response and included observed inflorescence density as a log-offset. We added one to the CNN estimated density offset because in some cases no flowers were detected in images. Fixed effects included categorical year (*β*_*y*_) and continuous days since flowering (*β*_*f*_*f, β*_*g*_*f*^2^) which was calculated using plant species-specific initial flowering dates. We modeled days since flowering with a linear and quadratic term to capture parabolic variation in the relative density of closed or dead flowers to open flowers (Eq. 1) as well as in the number of flowers per inflorescence (Eq. 2). We also included plant species as an effect on the intercept, as well as the coefficients for days since flowering. In the first model, plant species was modeled as a random effect 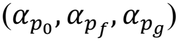 with seven groups, while in the second model plant species was modeled as a categorical fixed effect 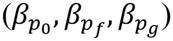 because there were only two groups. For both models, we used uninformative and weakly informative priors capturing ten times the expected value of the data (see SI Appendix B). We found that the relationships in both statistical models were well defined by the data (SI Fig. 1, 2). Estimates of observed density were sampled from the posterior distribution of the first model to fit the functional response models (see next). We sampled the posterior distribution of the first model one hundred times to propagate uncertainty downstream; however, functional response model performance did not vary significantly between samples. For *D. barbeyi* and *Lupinus* spp., estimates of observed flower density were sampled from the posterior distribution of the second model using posterior samples from the first model as inputs. We only sampled the posterior distribution of the second model once.

### Functional Response Models

We developed two Bayesian hierarchical Poisson models to relate flower visits (*v*) to flower density (*R*). The first model reflected a Type I response (Eq. 3) and the second a Type II response (Eq. 4).

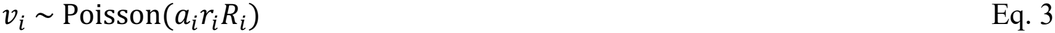

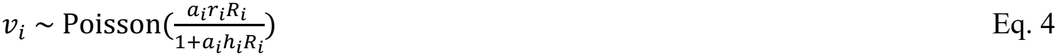

These models were fit to data for 2,397 flower patches and 736 foraging paths. Among these, *Delphinium barbeyi* was visited in 1,238 flower patches and 359 foraging paths, *Erigeron speciosus* was visited in 75 flower patches and 28 foraging paths, *Helianthella quinquenervis* was visited in 53 flower patches and 45 foraging paths, *Heliomeris multiflora* was visited in 20 flower patches and 14 foraging paths, *Lupinus* spp. was visited in 314 flower patches and 110 foraging paths, *Potentilla pulcherrima* was visited in 627 flower patches and 144 foraging paths, and *Pyrrocoma crocea* was visited in 70 flower patches and 36 foraging paths. In cases where bumble bees visited more than one plant species along their foraging path, the foraging rates for each plant species were modelled with respect to their own flower density. The response variable of interest was bumble bee foraging rate, calculated as flower visits divided by residence time, however, to maintain statistical power, we modeled flower visits (*v*) as the response and included residence time (*r*) as a scalar.

Attack rate (*a*, Eq. 5) and handling time (*h*, Eq. 6) were both modeled with a log-link.

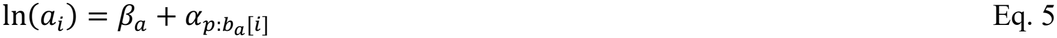

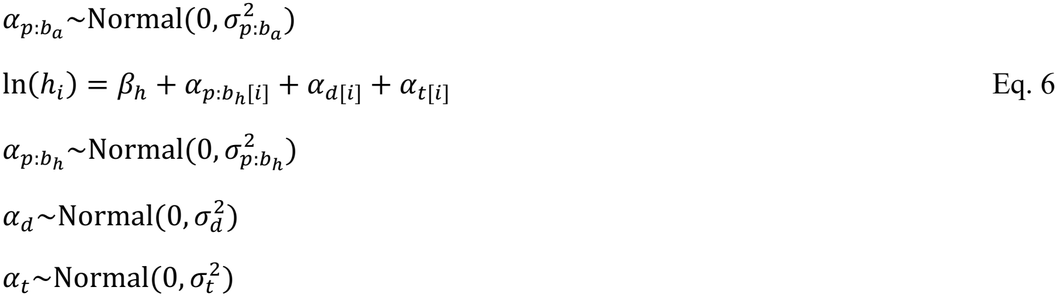

Attack rate and handling time models included a random intercept effect for interactions among plant and bumble bee species (*p*: *b*_*a*_, *p*: *b*_*h*_, 28 groups at both spatial scales). However, only the handling time model included random intercept effects for sample date (*d*, 48 groups at both spatial scales) and foraging path (*t*, 684 groups at the flower-patch scale and 663 groups at the foraging-path scale). Observations within the same foraging path group at the foraging-path scale occurred when bumble bees visited multiple plant species. The attack rate model did not include sample date and foraging path effects because the data contained insufficient information to constrain attack rate estimates. We also assessed models including fixed effects for temperature, time of day, days since flowering, and spatial autocorrelation but found that none explained significant variation in foraging rate when accounting for species identity and the non-independence of data collected on the same date and within the same foraging path. All models used uninformative and weakly informative priors (SI Appendix B). We fit each model one hundred times, once for each posterior sample of flower density. The cumulative posterior distributions across all one hundred models therefore captured the uncertainty in both the model estimating observed density (Eq. 1) and the model estimating flower visits (Eq. 3-6).

To compare model performance, we computed expected log pointwise predictive density (elpd) with K-fold cross validation using the *kfold* function in the loo (version 2.9.0)^75^ and brms (version 2.23.0)^74^ packages in R (version 4.2.2). We performed K-fold cross validation with ten folds in which date, and therefore foraging path, groups were maintained within folds. The Type II and I models were refit to data in nine folds and then used to estimate the Poisson probability of observing flower visits in the remaining fold; this process was repeated ten times, once for each fold. For each observation in the remaining fold, Poisson probabilities were generated for and averaged over many posterior samples of attack rate and handling time from refitted models. The log average probabilities were then summed across all data points to generate elpd; greater (less negative) elpd values indicate better predictive performance. We compared models using the difference in elpd (Δelpd, Type II minus Type I) averaged across models fit to different posterior samples of flower density as well as the within- and across-sample standard deviations.

### Measuring Saturation

To compare saturation of Type II responses for 28 mutualistic interactions characterized in this study with 2,152 antagonistic interactions characterized in previous literature, we evaluated the saturation index^20^. The saturation index is the proportional reduction in foraging rates between the Type II and I responses (Eq. 7).

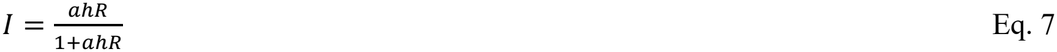

We evaluated the saturation index at low, medium, and high resource density (*R*). For antagonistic interactions, resource density was estimated using the 10^th^, 50^th^, and 90^th^ posterior percentiles from a mass-abundance scaling model^20^. The saturation index was then calculated using attack rate and handling time estimates from the FoRAGE database^20^. For mutualistic interactions, resource density was estimated at the 10^th^, 50^th^, and 90^th^ percentiles of observed flower densities estimated with Eq. 1 and 2 at the flower patch and foraging path scales. The saturation index was then calculated using median posterior attack rate and handling time estimates in the Type II model. Because the posterior attack rate distributions were so diffuse, we additionally evaluated the saturation index at the 10^th^ and 90^th^ posterior percentiles of attack rate (SI Fig. 6).

### Population Models

To evaluate the population-dynamic consequences of the Type II functional response, we defined the following consumer-resource models for mutualistic (Eq. 8, 9) and antagonistic (Eq. 8, 10) interactions.

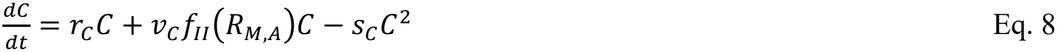

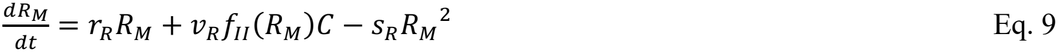

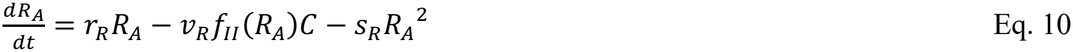

In these models, consumer (*C*) and resource (*R*_*M,A*_) populations have an intrinsic growth rate (*r*_*C*_, *r*_*R*_) and exhibit self-limitation (*s*_*C*_, *s*_*R*_). The Type II functional response of per-consumer foraging rate is defined by *f*_*II*_(*R*_*M,A*_) (Eq. 11).

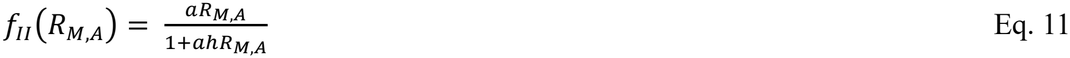

When the interaction is mutualistic both consumer and resource populations grow with the term multiplying total foraging rate (*f*_*II*_(*R*_*M,A*_)*C*) by conversion efficiency (*v*_*C*_, *v*_*R*_). In contrast, when the interaction is antagonistic, resource populations decrease with this term. For both models, resources are assumed to be facultative, meaning their intrinsic growth rate is positive, because obligate resources are infeasible for antagonistic interactions. The antagonistic model is equivalent to Bazykin’s model^44^ but when consumers are obligate, meaning their intrinsic growth rate is negative, and they do not exhibit self-limitation it simplifies to the Rosenzweig-MacArthur model^42^. We explored the sensitivity of both models to variation in attack rate to reflect variation in search times between mutualistic and antagonistic consumers. We assessed stability as the resilience of a system to density perturbations^76^. Resilience increases when (1) an equilibrium point is present and locally stable, (2) the equilibrium densities of consumers and resources are high, and (3) the basin of attraction for a high-density stable equilibrium is large in the presence of a saddle equilibrium.

**Table 1.** Parameter units for the population models for mutualisms and antagonisms.

| **Parameter** | **Units** |
|---|---|
| *r* | 1/*time* |
| *s<sub>C</sub>*, *s<sub>R</sub>* | 1/*C* \* *time*, 1/*R<sub>M,A</sub>* \* *time* |
| *a* | 1/*time* |
| *h* | *time*/*R<sub>M,A</sub>* |
| *v<sub>C</sub>*, *v<sub>R</sub>* | 1/*R<sub>M,A</sub>*, 1/*C* |

## Acknowledgements

We thank Dr. Elizabeth Crone and Dr. Neal Williams for providing feedback on the empirical methods, Lauren Mossman and Alaina Stockdill for providing feedback on the theoretical analysis, Dr. Kayla Hale, Dr. Neal Williams, and Dr. Elizabeth Crone for providing feedback on the manuscript, and Annie Colgan for providing conceptual feedback throughout. This work was funded by the NSF (DEB-2129757 grant and Graduate Research Fellowship Program), University of California Davis (Jastro & Shields grant), Rocky Mountain Biological Laboratory (graduate research grant), Davis Botanical Society (graduate research grant), Botanical Society of America (Bill Dahl grant), American Museum of Natural History (Theodore Roosevelt Memorial grant), and the Colorado Native Plant Society (John Marr grant).

## Literature Cited

1. Murdoch, W. W., Briggs, C. J. & Nisbet, R. M. Consumer-Resource Dynamics. (Princeton University Press, 2003).

2. Bronstein, J. L. Our Current Understanding of Mutualism. The Quarterly Review of Biology 69, 31–51 (1994).

3. Bronstein, J. L. The Study of Mutualism, Past, Present, and Future. The American Naturalist 207, 1–13 (2026).

4. Valdovinos, F. S. Revealing the Swan: Transforming Mutualism from Peripheral to a Core Pillar of Ecological Theory. Authorea preprint 10.22541/authorea.15003063/v1 (2026).

5. Holland, J. N. & DeAngelis, D. L. A consumer–resource approach to the density-dependent population dynamics of mutualism. Ecology 91, 1286–1295 (2010).

6. Westphal, C., Steffan-Dewenter, I. & Tscharntke, T. Foraging trip duration of bumblebees in relation to landscape-wide resource availability. Ecological Entomology 31, 389–394 (2006).

7. Vázquez, D. P. et al. The strength of plant–pollinator interactions. Ecology 93, 719–725 (2012).

8. Solomon, M. E. The Natural Control of Animal Populations. Journal of Animal Ecology 18, 1–35 (1949).

9. Holling, C. S. Some Characteristics of Simple Types of Predation and Parasitism. The Canadian Entomologist 91, 385–398 (1959).

10. Novak, M., Coblentz, K. E. & DeLong, J. P. In Defense of Type I Functional Responses: The Frequency and Population Dynamic Effects of Feeding on Multiple Prey at a Time. The American Naturalist 206, 347–361 (2025).

11. Holling, C. S. The Components of Predation as Revealed by a Study of Small-Mammal Predation of the European Pine Sawfly. The Canadian Entomologist 91, 293–320 (1959).

12. Hale, K. R. S. & Valdovinos, F. S. Ecological theory of mutualism: Robust patterns of stability and thresholds in two-species population models. Ecology and Evolution 11, 17651–17671 (2021).

13. Gause, G. F. & Witt, A. A. Behavior of Mixed Populations and the Problem of Natural Selection. The American Naturalist 69, 596–609 (1935).

14. Vandermeer, J. H. & Boucher, D. H. Varieties of mutualistic interaction in population models. Journal of Theoretical Biology 74, 549–558 (1978).

15. May, R. Stability and Complexity in Model Ecosystems. (Princeton University Press, 1973).

16. Wright, D. H. A Simple, Stable Model of Mutualism Incorporating Handling Time. The American Naturalist 134, 664–667 (1989).

17. Soberon, J. M. & Martinez Del Rio, C. The dynamics of a plant-pollinator interaction. Journal of Theoretical Biology 91, 363–378 (1981).

18. Uiterwaal, S. F., Lagerstrom, I. T., Lyon, S. R. & DeLong, J. P. FoRAGE database: A compilation of functional responses for consumers and parasitoids. Ecology 103, e3706 (2022).

19. Jeschke, J. M., Kopp, M. & Tollrian, R. Consumer-food systems: why type I functional responses are exclusive to filter feeders. Biological Reviews 79, 337–349 (2004).

20. Coblentz, K. E., Novak, M. & DeLong, J. P. Predator feeding rates may often be unsaturated under typical prey densities. Ecology Letters 26, 302–312 (2023).

21. Feldman, T. S. Pollinator aggregative and functional responses to flower density: does pollinator response to patches of plants accelerate at low-densities? Oikos 115, 128–140 (2006).

22. Essenberg, C. J. Explaining Variation in the Effect of Floral Density on Pollinator Visitation. The American Naturalist 180, 153–166 (2012).

23. Heinrich, B. Resource heterogeneity and patterns of movement in foraging bumblebees. Oecologia 40, 235–245 (1979).

24. Wright, D. H. Patch dynamics of a foraging assemblage of bees. Oecologia 65, 558–565 (1985).

25. Dreisig, H. Ideal Free Distributions of Nectar Foraging Bumblebees. Oikos 72, 161–172 (1995).

26. Cervantes-Loreto, A., Ayers, C. A., Dobbs, E. K., Brosi, B. J. & Stouffer, D. B. The context dependency of pollinator interference: How environmental conditions and co-foraging species impact floral visitation. Ecology Letters 24, 1443–1454 (2021).

27. Holland, J. N., DeAngelis, D. L. & Bronstein, J. L. Population Dynamics and Mutualism: Functional Responses of Benefits and Costs. The American Naturalist 159, 231–244 (2002).

28. Forrest, J. R. K. & Thomson, J. D. An examination of synchrony between insect emergence and flowering in Rocky Mountain meadows. Ecological Monographs 81, 469–491 (2011).

29. CaraDonna, P. J. et al. Interaction rewiring and the rapid turnover of plant–pollinator networks. Ecology Letters 20, 385–394 (2017).

30. Inouye, D. W. Resource Partitioning in Bumblebees: Experimental Studies of Foraging Behavior. Ecology 59, 672–678 (1978).

31. Goulson, D. Bumblebees: Their Behaviour and Ecology. (Oxford University Press, 2003).

32. Ray, C. & Hastings, A. Density Dependence: Are We Searching at the Wrong Spatial Scale? Journal of Animal Ecology 65, 556–566 (1996).

33. Schellhorn, N. A. & Andow, D. A. Response of coccinellids to their aphid prey at different spatial scales. Population Ecology 47, 71–76 (2005).

34. Nielsen, A. et al. Pollinator community responses to the spatial population structure of wild plants: A pan-European approach. Basic and Applied Ecology 13, 489–499 (2012).

35. Essenberg, C. J. Scale-dependent shifts in the species composition of flower visitors with changing floral density. Oecologia 171, 187–196 (2013).

36. Schmid, B. et al. Responses of nectar-feeding birds to floral resources at multiple spatial scales. Ecography 39, 619–629 (2016).

37. Murakoshi, N., Itagaki, T., Oguro, M. & Sakai, S. Effects of floral display size, local open raceme density, patch size, and distance between patches on pollinator behaviour in Salvia nipponica. Scientific Reports 14, 967 (2024).

38. Chittka, L., Thomson, J. D. & Waser, N. M. Flower Constancy, Insect Psychology, and Plant Evolution. Naturwissenschaften 86, 361–377 (1999).

39. Brosi, B. J. & Briggs, H. M. Single pollinator species losses reduce floral fidelity and plant reproductive function. Proceedings of the National Academy of Sciences 110, 13044–13048 (2013).

40. Heinrich, B. ‘Majoring’ and ‘Minoring’ by Foraging Bumblebees, Bombus Vagans: An Experimental Analysis. Ecology 60, 245–255 (1979).

41. Dunlap, A. S., Papaj, D. R. & Dornhaus, A. Sampling and tracking a changing environment: persistence and reward in the foraging decisions of bumblebees. Interface Focus 7, 20160149 (2017).

42. Rosenzweig, M. L. & MacArthur, R. H. Graphical Representation and Stability Conditions of Predator-Prey Interactions. The American Naturalist 97, 209–223 (1963).

43. McCann, K. S. Food Webs. (Princeton University Press, 2011).

44. Bazykin, A. D. Nonlinear Dynamics of Interacting Populations. vol. 11 (World Scientific Series on Nonlinear Science, 1998).

45. Eby, L. A., Rudstam, L. G. & Kitchell, J. F. Predator responses to prey population dynamics: an empirical analysis based on lake trout growth rates. Canadian Journal of Fisheries and Aquatic Sciences 52, 1564–1571 (1995).

46. Nilsen, E. B., Linnell, J. D. C., Odden, J. & Andersen, R. Climate, season, and social status modulate the functional response of an efficient stalking predator: the Eurasian lynx. Journal of Animal Ecology 78, 741–751 (2009).

47. González-Suárez, M. et al. Disentangling the effects of predator body size and prey density on prey consumption in a lizard. Functional Ecology 25, 158–165 (2011).

48. Abrams, P. A. The Evolution of Predator-Prey Interactions: Theory and Evidence. Annual Review of Ecology, Evolution, and Systematics 31, 79–105 (2000).

49. Schiestl, F. P. & Johnson, S. D. Pollinator-mediated evolution of floral signals. Trends in Ecology & Evolution 28, 307–315 (2013).

50. Laverty, T. M. & Plowright, R. C. Flower handling by bumblebees: a comparison of specialists and generalists. Animal Behaviour 36, 733–740 (1988).

51. Laverty, T. M. Bumble bee learning and flower morphology. Animal Behaviour 47, 531–545 (1994).

52. Chittka, L., Gumbert, A. & Kunze, J. Foraging dynamics of bumble bees: correlates of movements within and between plant species. Behavioral Ecology 8, 239–249 (1997).

53. Thomson, J. D. Trapline foraging by bumblebees: I. Persistence of flight-path geometry. Behavioral Ecology 7, 158–164 (1996).

54. Ohashi, K. & Thomson, J. D. Trapline foraging by pollinators: its ontogeny, economics and possible consequences for plants. Annals of Botany 103, 1365–1378 (2009).

55. Lihoreau, M., Chittka, L. & Raine, N. E. Travel Optimization by Foraging Bumblebees through Readjustments of Traplines after Discovery of New Feeding Locations. The American Naturalist 176, 744–757 (2010).

56. Goulson, D. Why do pollinators visit proportionally fewer flowers in large patches? Oikos 91, 485–492 (2000).

57. Ohashi, K. & Yahara, T. Visit larger displays but probe proportionally fewer flowers: counterintuitive behaviour of nectar-collecting bumble bees achieves an ideal free distribution. Functional Ecology 16, 492–503 (2002).

58. Knight, M. E. et al. An interspecific comparison of foraging range and nest density of four bumblebee (Bombus) species. Molecular Ecology 14, 1811–1820 (2005).

59. Darvill, B., Knight, M. E. & Goulson, D. Use of genetic markers to quantify bumblebee foraging range and nest density. Oikos 107, 471–478 (2004).

60. Osborne, J. L. et al. Bumblebee flight distances in relation to the forage landscape. Journal of Animal Ecology 77, 406–415 (2008).

61. Kennedy, C. M. et al. A global quantitative synthesis of local and landscape effects on wild bee pollinators in agroecosystems. Ecology Letters 16, 584–599 (2013).

62. Redhead, J. W. et al. Effects of habitat composition and landscape structure on worker foraging distances of five bumble bee species. Ecological Applications 26, 726–739 (2016).

63. Bastolla, U. et al. The architecture of mutualistic networks minimizes competition and increases biodiversity. Nature 458, 1018–1020 (2009).

64. Valdovinos, F. S., Moisset de Espanés, P., Flores, J. D. & Ramos-Jiliberto, R. Adaptive foraging allows the maintenance of biodiversity of pollination networks. Oikos 122, 907–917 (2013).

65. Rohr, R. P., Saavedra, S. & Bascompte, J. On the structural stability of mutualistic systems. Science 345, 1253497 (2014).

66. Jocher, G. & Qiu, J. Ultralytics YOLO11. (2024).

67. Xu, R. et al. Aerial Images and Convolutional Neural Network for Cotton Bloom Detection. Frontiers in Plant Science 8, 2235 (2018).

68. Gallmann, J. et al. Flower Mapping in Grasslands with Drones and Deep Learning. Frontiers in Plant Science 12, 774965 (2022).

69. Basavegowda, D. H., Schleip, I., Mosebach, P. & Weltzien, C. Deep learning-based detection of indicator species for monitoring biodiversity in semi-natural grasslands. Environmental Science and Ecotechnology 21, 100419 (2024).

70. Schnalke, M., Funk, J. & Wagner, A. Bridging technology and ecology: enhancing applicability of deep learning and UAV-based flower recognition. Frontiers in Plant Science 16, 1498913 (2025).

71. John, A., Theobald, E. J., Cristea, N., Tan, A. & Hille Ris Lambers, J. Using photographs and deep neural networks to understand flowering phenology and diversity in mountain meadows. Remote Sensing in Ecology and Conservation 10, 480–499 (2024).

72. Inouye, D. W. Effects of climate change on phenology, frost damage, and floral abundance of montane wildflowers. Ecology 89, 353–362 (2008).

73. Inouye, D. W. & Taylor Jr., O. R. A Temperate Region Plant-Ant-Seed Predator System: Consequences of Extra Floral Nectar Secretion by Helianthella Quinquenervis. Ecology 60, 1–7 (1979).

74. Bürkner, P.-C. et al. brms: Bayesian Regression Models using ‘Stan’. (2025).

75. Vehtari, A. et al. loo: Efficient Leave-One-Out Cross-Validation and WAIC for Bayesian Models. (2025).

76. Holling, C. S. Resilience and Stability of Ecological Systems. (Annual Review of Ecology, Evolution, and Systematics, 1973).

