## Supplemental Information for "Pollinators, unlike predators, forage at saturation which stabilizes mutualisms but destabilizes antagonisms"

Sabine Dritz
[sjdritz@ucdavis.edu](mailto:sjdritz@ucdavis.edu)

**Table of Contents**

- **SI Appendix A:** Detailed methods for estimating flower density with a CNN trained on UAV images
  - **SI Table A1:** Class representation in the training dataset with and without the weighted data loader.
  - **SI Table A2:** CNN performance of each plant species measured using precision, recall, and mAP50 in the validation dataset.
  - **SI Figure A1:** CNN performance over training iterations in the training and validation dataset.
  - **SI Figure A2:** Confusion matrix from the training dataset.
  - **SI Figure A3:** Precision-Recall curve generated from the final validation in the training dataset.
- **SI Appendix B:** Detailed methods for fitting Bayesian statistical models
- **SI Figure 1:** (A) Observed density plotted against average posterior predicted density and CNN estimated density. These plots include data from all plant species and density represents flowers for *P. pulcherrima* and inflorescences for all other plant species. (B) Observed flower density plotted against average posterior predicted flower density and inflorescence density for only *D. barbeyi* and *Lupinus spp.*
- **SI Figure 2:** Histogram of the quotient of CNN estimated density and observed density for flowers of *P. pulcherrima* and inflorescences of all other plant species.
- **SI Figure 3:** Flower visits observed in the data plotted against average posterior predicted flower visits for Type I and II models fit to one posterior sample of observed flower density at the flower-patch and foraging-patch scale.
- **SI Figure 4:** Posterior distributions of attack rate and handling time for each plant species at the flower-patch and foraging-path scale.
- **SI Table 1:** Posterior median and 95% credible intervals for handling time and attack rate for each plant species at the flower-patch and foraging-path scale.
- **SI Figure 5:** Type II functional responses of per-bumble bee foraging rates with respect to flower density for each plant-bumble bee species pair at the flower-patch and foraging-path scale.
- **SI Figure 6:** Histogram of saturation indices calculated for predator-prey interactions and for plant-pollinator interactions.
- **SI Figure 7:** Bifurcation diagrams showing the effect of increasing attack rate on the equilibrium density of resources and consumers in a mutualism model and antagonism model when consumers are obligate or facultative.
- **SI Figure 8.** Histograms of flower density for each plant species at the flower-patch scale and the foraging-path scale.
- **SI Figure 9:** Histogram of bumblebee flight distances between flower patches for each plant species.

**SI Appendix A:**

The survey meadow spanned 5,500 square meters so that bumblebees could be pursued for long durations along their foraging paths. We flew the UAV at 11am when lighting was optimal and set the exposure value to -1.7 to help distinguish between neighboring flowers. The mission captured images with front and side overlap of 90% and each image had a resolution of 1.5 mm/pixel. To maintain spatial accuracy of the orthomosaic built using with Agisoft Metashape^1^, we evenly distributed eight ground control points across the meadow.

To develop the dataset to train the CNN, we annotated 1,517 flower patch images from summer 2024 and 100 flower patch images from summer 2025; the second round of images targeted plant species underrepresented in the first dataset. We reviewed each image two to three times to ensure correct and consistent annotations. We initially annotated images with bounding boxes in Label Studio^2^ and converted these bounding boxes to polygons using the Segment Anything Model (SAM)^3^. Later, we updated the workflow in Roboflow^4^ which automatically uses SAM for polygon labeling. We then cleaned the annotated dataset to remove any polygons that were corrupt, unreasonably small, or duplicates; we defined duplicates as two polygons with greater than 95% IOU. Given the wide range in flower density among plant species, the annotated dataset demonstrated significant class imbalance. To overcome the adverse effects of class imbalance on model performance without reducing the training dataset, we used a weighted data loader^5^ for model training (SI Table A1).

We trained the CNN, using default hyperparameters for image augmentation, for 200 epochs to allow performance metrics to saturate (SI Fig. A1). We measured model performance using the mean average precision at a fixed IOU threshold of 0.50 (mAP50). This metric depends on the relative frequency of true positives, false positives, and false negatives (SI Fig. A2). For mAP50, true positives are flower detections with greater than 0.50 intersection over union (IOU) with flower annotations. Precision is the proportion of true positives to total positives detected by the model, recall is the proportion of true positives to total positives in the annotations, and average precision is the area under the precision-recall curve (SI Fig. A3).

**SI Table A1:** Class representation in the training dataset with and without the weighted data loader.

| **Plant Species** | **Unweighted** | **Weighted** |
| --- | --- | --- |
| *Delphinium barbeyi* | 1,558 | 2,008 |
| *Erigeron speciosus* | 3,438 | 6,536 |
| *Helianthella quinquenervis* | 729 | 1,189 |
| *Heliomeris multiflora* | 272 | 2,729 |
| *Lupine spp.* | 838 | 6,000 |
| *Potentilla pulcherrima* | 27,601 | 23,608 |
| *Pyrrocoma crocea* | 663 | 2,117 |

**SI Table A2:** CNN performance of each plant species measured using precision, recall, and mAP50 in the validation dataset.

| **Plant Species** | **Precision** | **Recall** | **mAP-50** |
| --- | --- | --- | --- |
| *Delphinium barbeyi* | 0.807 | 0.752 | 0.797 |
| *Erigeron speciosus* | 0.880 | 0.843 | 0.890 |
| *Helianthella quinquenervis* | 0.764 | 0.624 | 0.709 |
| *Heliomeris multiflora* | 0.780 | 0.810 | 0.817 |
| *Lupine spp.* | 0.898 | 0.898 | 0.929 |
| *Potentilla pulcherrima* | 0.882 | 0.818 | 0.866 |
| *Pyrrocoma crocea* | 0.855 | 0.940 | 0.932 |

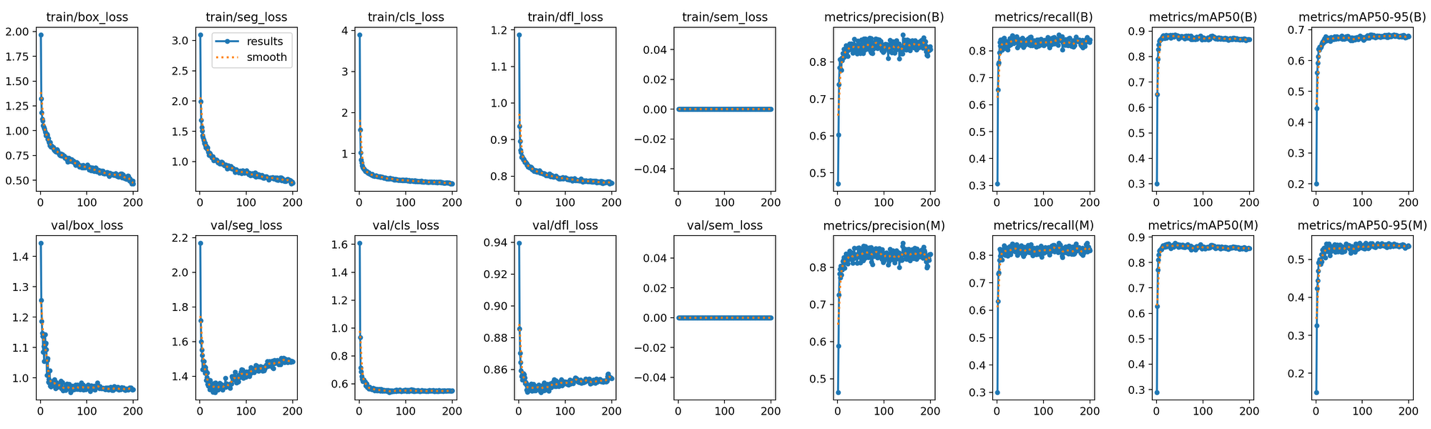

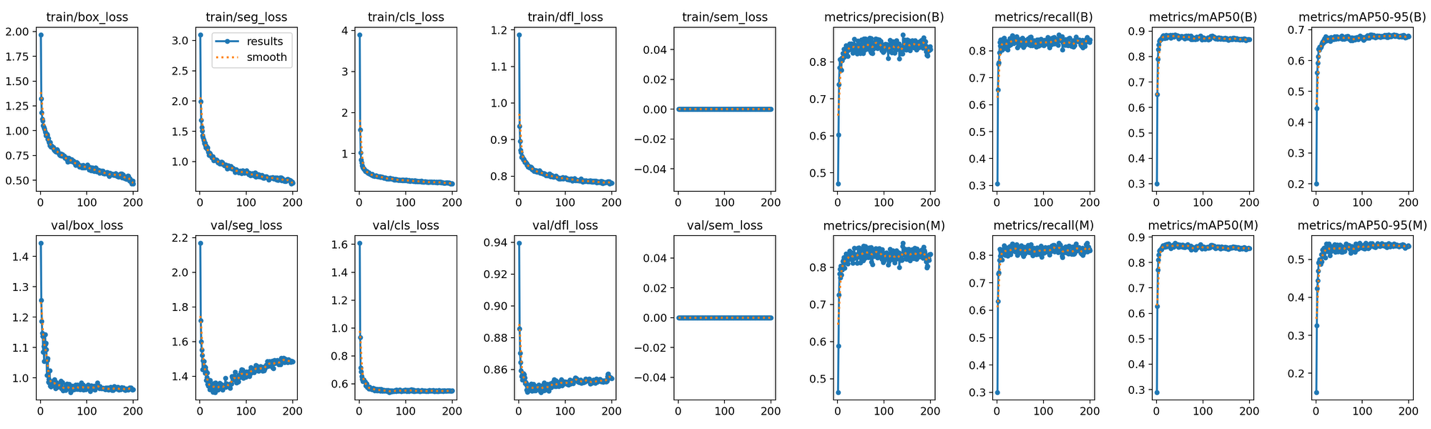

**SI Figure A1.** CNN performance over training iterations in the training and validation dataset.

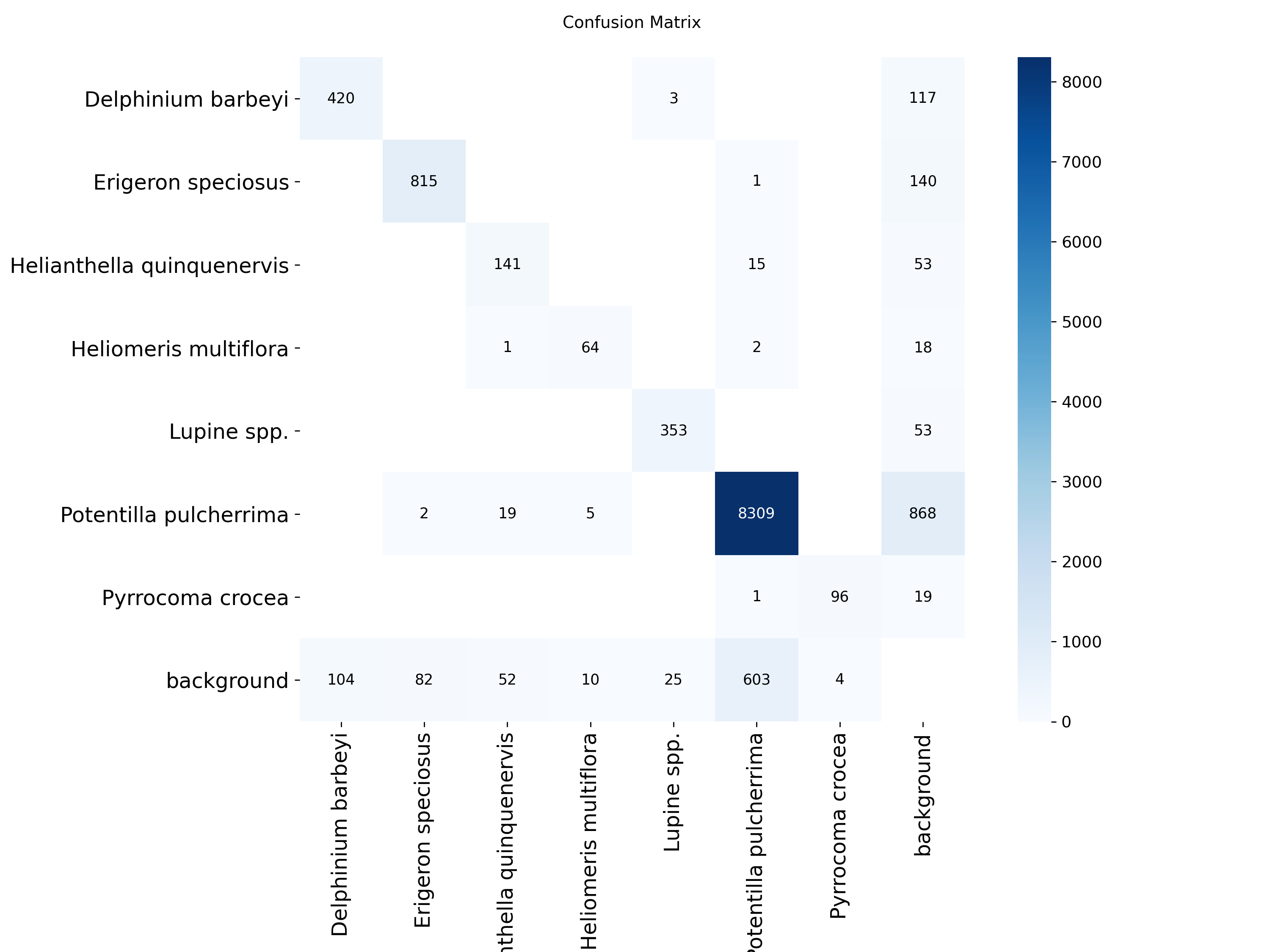

**SI Figure A2.** Confusion matrix from the training dataset.

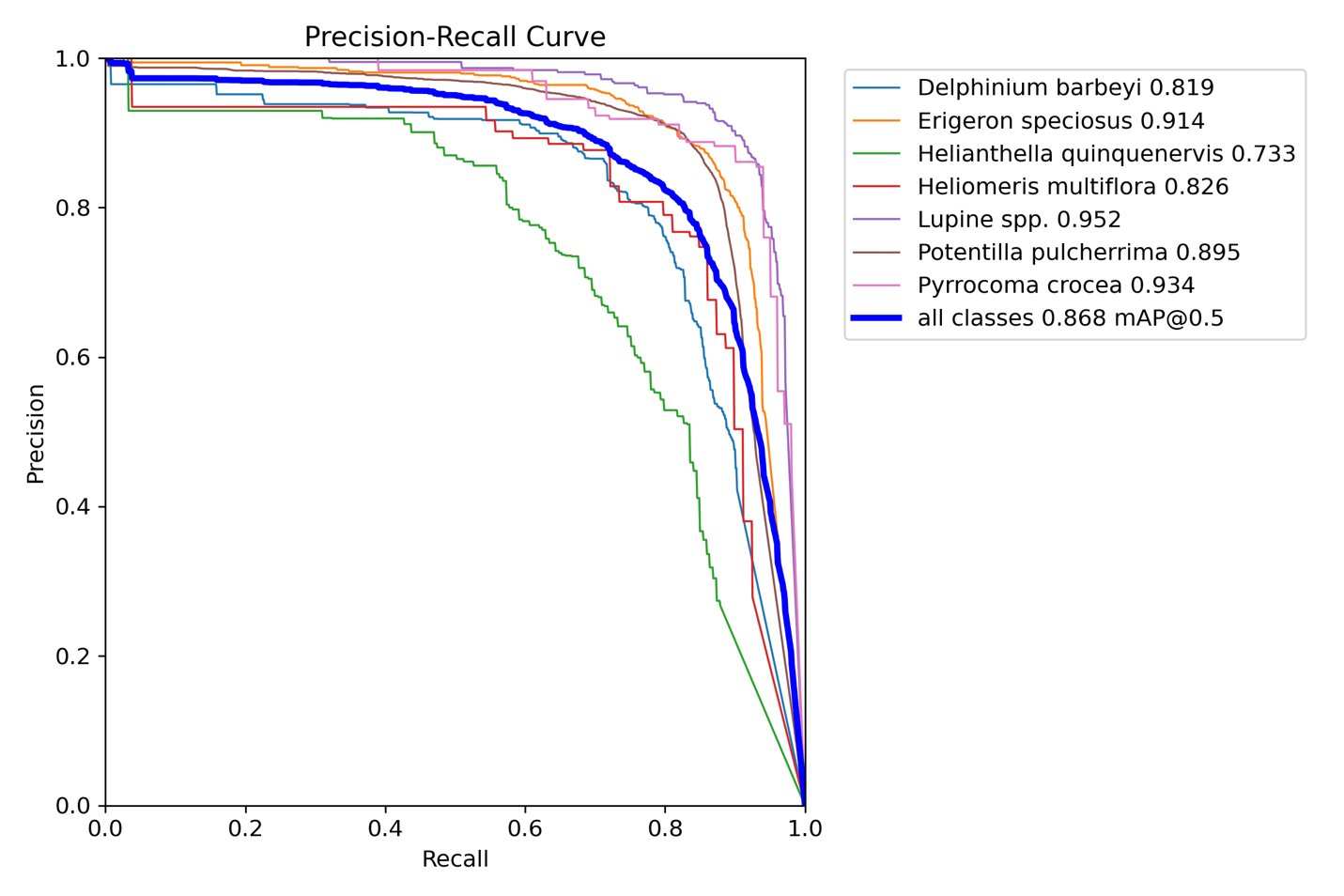

**SI Figure A3.** Precision-Recall curve generated from the final validation in the training dataset.

**SI Appendix B:**

Both models relating observed density in ground truth flower patches to CNN estimated density in flower-patch images were run across 4 chains for 2000 iterations. All models relating flower density to flower visits at the flower-patch scale were run across 4 chains for 3000 iterations. All functional response models relating flower density to flower visits at the foraging-path scale were run across 4 chains for 4000 iterations. To improve convergence, continuous fixed effects were scaled and “adapt_delta” and “max_treedepth” were set to 0.99 and 12, respectively, which are the maximum values recommended in the Stan documentation^6^. Each functional response model was fit one hundred times, once for each posterior sample of observed flower density; about 6% and 3% of these models experienced convergence issues at the flower-patch and foraging-path scale, respectively, indicated by R* values greater than 1.02. The prior specification for each statistical model was as follows:

**Priors for model of observed density:**

$$\beta_{0}\sim\mathrm{Normal}(0,50)$$

$\beta_{y}, \beta_{f},\beta_{g}\sim\mathrm{Uniform}(-Inf,Inf)$

$$\sigma_{0},\sigma_{f},\sigma_{g}\sim\mathrm{Gamma}(1,0.05)$$

$Corr\left( p_{0},p_{f} \right)\sim\mathrm{LKJ}(1)$

$\theta\sim\mathrm{InvGamma}(0.4, 0.3)$

**Priors for model of observed flower density:**

$$\beta_{0}\sim\mathrm{Normal}(0,50)$$

$\beta_{p}, \beta_{y}, \beta_{f},\beta_{g}\sim\mathrm{Uniform}(-Inf,Inf)$

$\theta\sim\mathrm{InvGamma}(0.4, 0.3)$

**Priors for functional response models:**

$\beta_{a}\sim\mathrm{Normal}(0,20)$

$$\beta_{h}\sim\mathrm{Normal}(0,10)$$

$$\sigma_{{p:b}_{a}},\sigma_{{p:b}_{h}},\sigma_{d},\sigma_{t}\sim\mathrm{Gamma}(1,0.05)$$

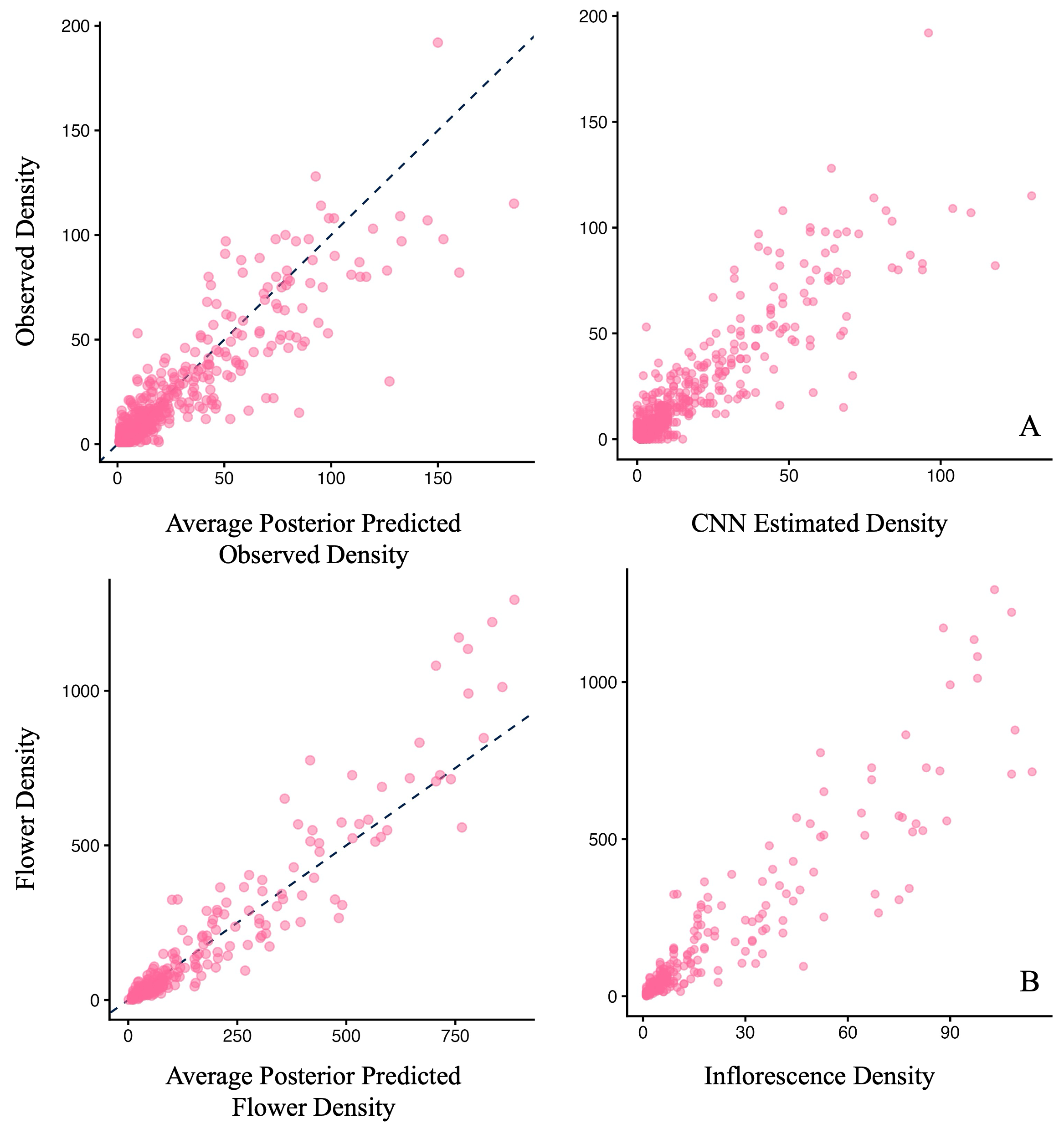

**SI Figure 1:** (A) Observed density plotted against average posterior predicted density and CNN estimated density. These plots include data from all plant species and density represents flowers for *P. pulcherrima* and inflorescences for all other plant species. (B) Observed flower density plotted against average posterior predicted flower density and inflorescence density for only *D. barbeyi* and *Lupinus* spp*.*

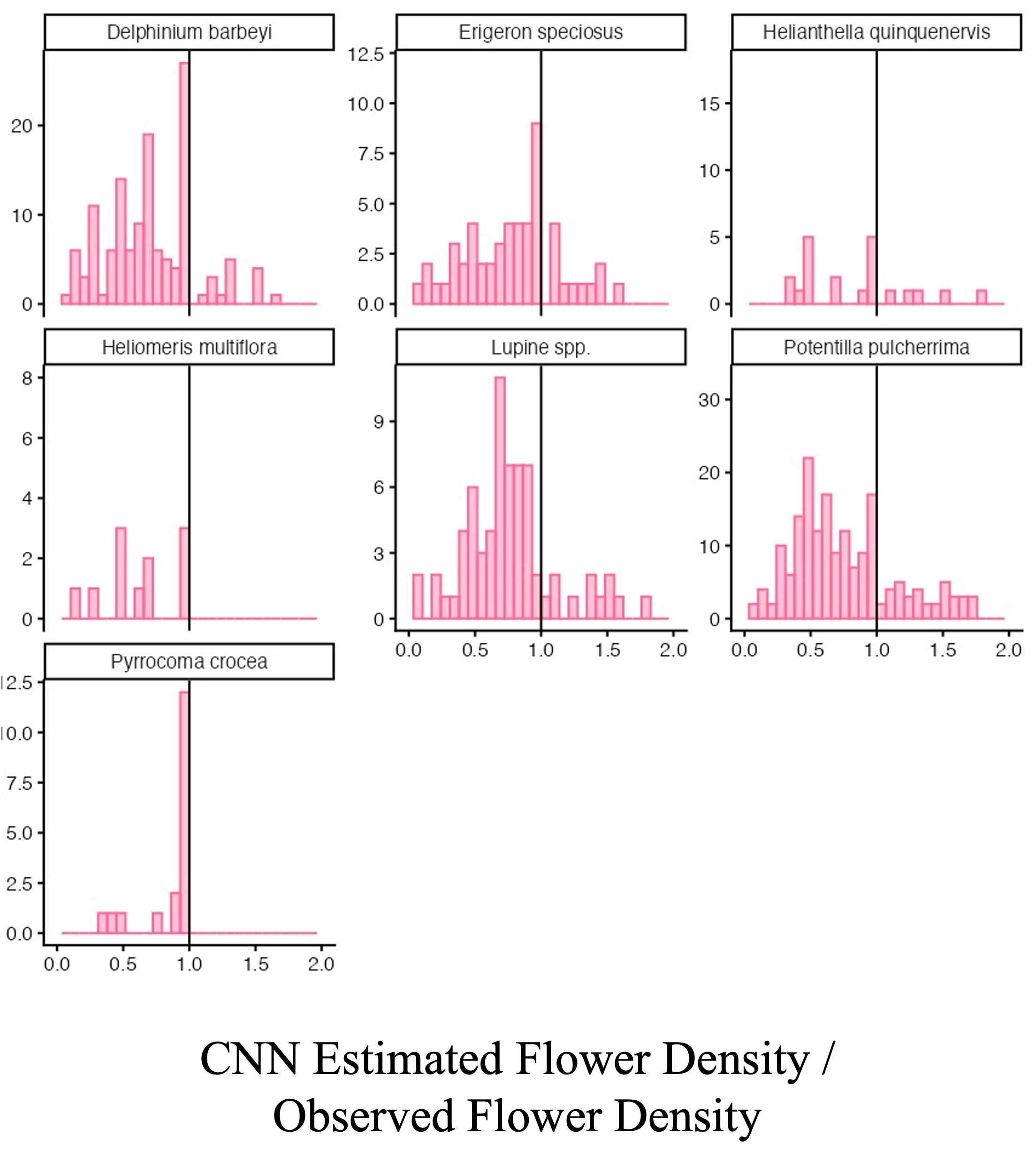

**SI Figure 2:** Histogram of the quotient of CNN estimated density and observed density for flowers of *P. pulcherrima* and inflorescences of all other plant species.

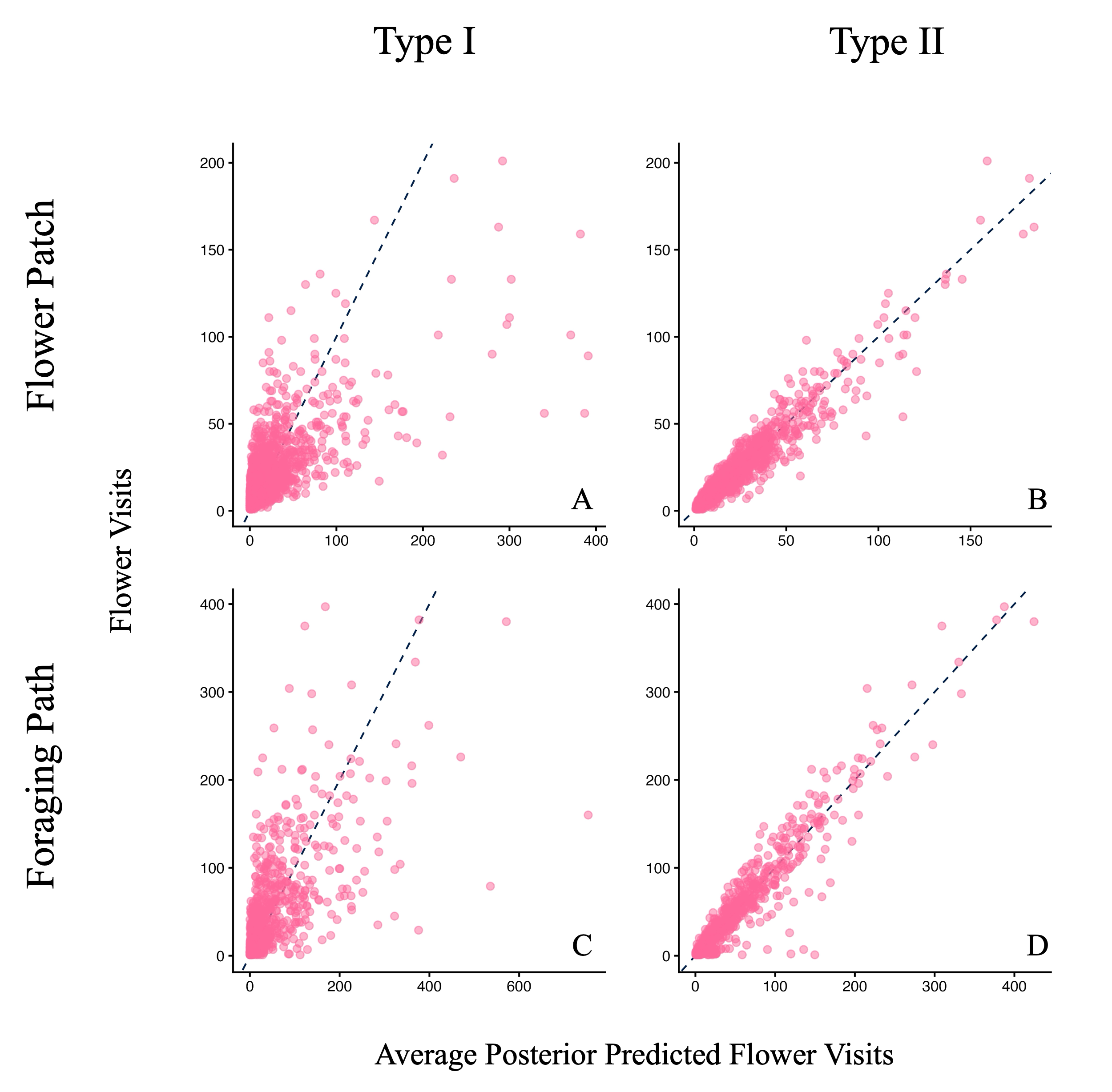

**SI Figure 3:** Flower visits observed in the data plotted against average posterior predicted flower visits for Type I and II models fit to one posterior sample of observed flower density at the flower-patch and foraging-patch scale. Functional response models used to generate this figure were simplified to exclude the random effect for foraging path which, when included, overfit the data.

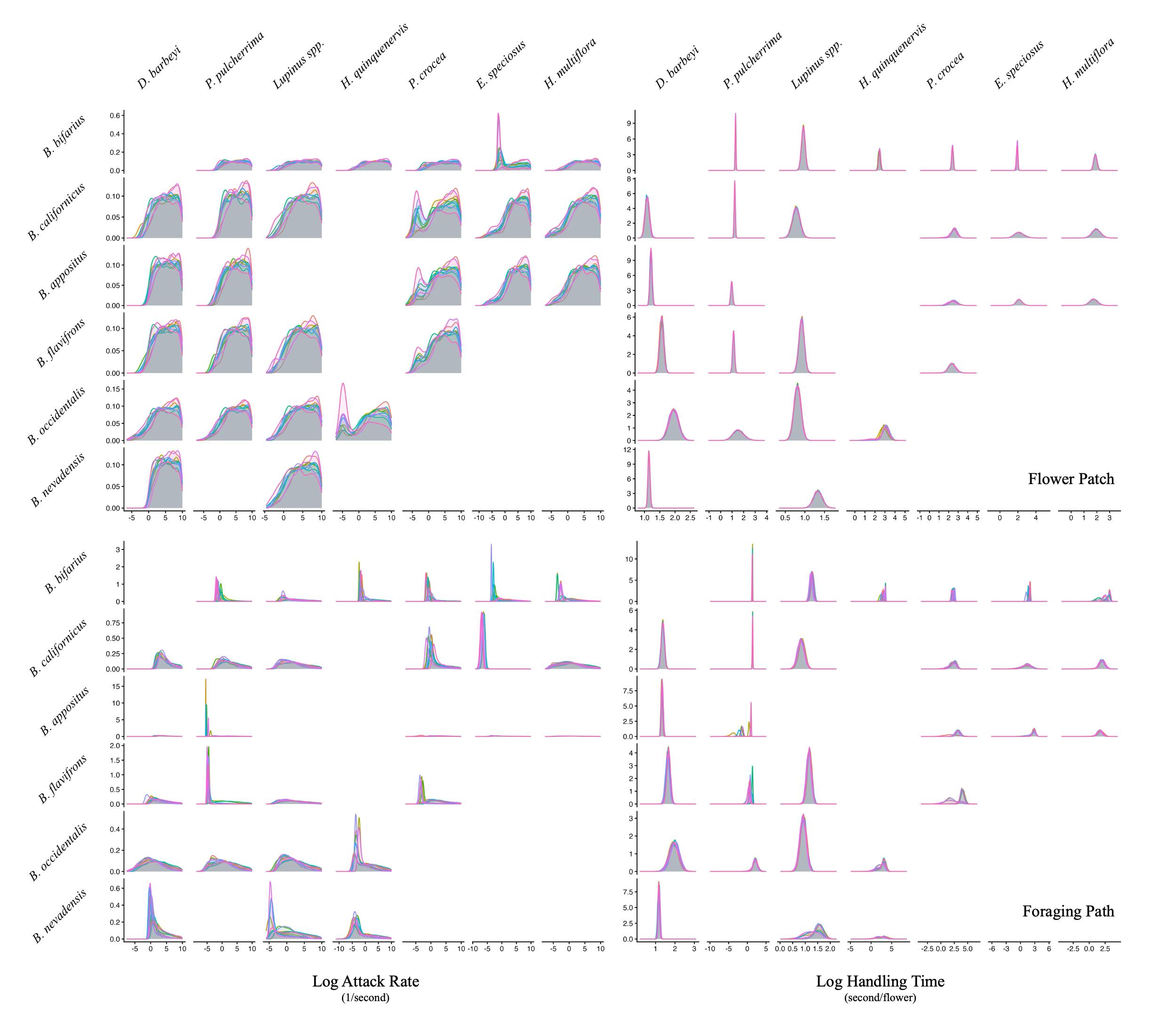

**SI Figure 4:** Posterior distributions of handling time and attack rate for each plant species at the flower-patch and foraging-path scale. In each plot are ten overlaid posterior distributions each with a unique color corresponding to one functional response model fit to one posterior sample of observed flower density. One hundred functional response models were fit overall.

**SI Table 1:** Posterior median and 95% credible intervals for handling time and attack rate for each plant species at the flower-patch and foraging-path scale.

| **Spatial Scale** | **Parameter** | **Plant Species** | **Bombus Species** | **Median** | **95% Credible Interval** |
| --- | --- | --- | --- | --- | --- |
| Flower Patch | Handling Time | *D. barbeyi* | *B. appositus* | 3.38 | [3.15, 3.64] |
|  |  |  | *B. californicus* | 2.97 | [2.58, 3.42] |
|  |  |  | *B. flavifrons* | 4.81 | [4.21, 5.5] |
|  |  |  | *B. nevadensis* | 3.15 | [2.95, 3.38] |
|  |  |  | *B. occidentalis* | 7.1 | [5.19, 9.73] |
|  |  | *E. speciosus* | *B. appositus* | 8.55 | [4.56, 17.52] |
|  |  |  | *B. bifarius* | 6.88 | [5.87, 7.94] |
|  |  |  | *B. californicus* | 8.41 | [3.22, 27.19] |
|  |  | *H. quinquenervis* | *B. bifarius* | 11.94 | [9.83, 14.57] |
|  |  |  | *B. occidentalis* | 21.2 | [5.92, 42.41] |
|  |  | *H. multiflora* | *B. appositus* | 5.76 | [3.15, 10.85] |
|  |  |  | *B. bifarius* | 6.64 | [5.13, 8.69] |
|  |  |  | *B. californicus* | 7.12 | [3.73, 14.13] |
|  |  | *Lupine spp.* | *B. bifarius* | 2.61 | [2.37, 2.87] |
|  |  |  | *B. californicus* | 2.18 | [1.8, 2.64] |
|  |  |  | *B. flavifrons* | 2.5 | [2.18, 2.86] |
|  |  |  | *B. nevadensis* | 3.79 | [3.03, 4.74] |
|  |  |  | *B. occidentalis* | 2.25 | [1.88, 2.69] |
|  |  | *P. pulcherrima* | *B. appositus* | 2.62 | [2.22, 3.1] |
|  |  |  | *B. bifarius* | 3.68 | [3.41, 3.95] |
|  |  |  | *B. californicus* | 3.42 | [3.08, 3.8] |
|  |  |  | *B. flavifrons* | 3.09 | [2.59, 3.69] |
|  |  |  | *B. occidentalis* | 4.67 | [1.93, 12.9] |
|  |  | *P. crocea* | *B. appositus* | 12.31 | [5.15, 28.64] |
|  |  |  | *B. bifarius* | 11.09 | [9.37, 13.12] |
|  |  |  | *B. californicus* | 13.47 | [5.99, 25.29] |
|  |  |  | *B. flavifrons* | 10.31 | [4.12, 24.22] |
|  | Attack Rate | *D. barbeyi* | *B. appositus* | 8336520.34 | [1.57, 9.83*1023] |
|  |  |  | *B. californicus* | 7667505.04 | [0.74, 8.62*1023] |
|  |  |  | *B. flavifrons* | 7546975.52 | [0.83, 8.75*1023] |
|  |  |  | *B. nevadensis* | 8833692.94 | [2.08, 8.25*1023] |
|  |  |  | *B. occidentalis* | 6808999.7 | [0.3, 7.75*1023] |
|  |  | *E. speciosus* | *B. appositus* | 6234829.04 | [0.15, 7.24*1023] |
|  |  |  | *B. bifarius* | 430510.76 | [0.07, 2.00*1023] |
|  |  |  | *B. californicus* | 5801737.26 | [0.09, 6.97*1023] |
|  |  | *H. quinquenervis* | *B. bifarius* | 7763266.79 | [0.86, 7.51*1023] |
|  |  |  | *B. occidentalis* | 3500233.12 | [0.01, 4.57*1023] |
|  |  | *H. multiflora* | *B. appositus* | 6752069.15 | [0.3, 7.78*1023] |
|  |  |  | *B. bifarius* | 7690284.99 | [0.79, 8.35*1023] |
|  |  |  | *B. californicus* | 6511535.15 | [0.19, 6.86*1023] |
|  |  | *Lupine spp.* | *B. bifarius* | 7965569.39 | [0.86, 8.66*1023] |
|  |  |  | *B. californicus* | 7593771.24 | [0.71, 8.38*1023] |
|  |  |  | *B. flavifrons* | 7656892.72 | [0.64, 8.43*1023] |
|  |  |  | *B. nevadensis* | 7162871.09 | [0.51, 8.95*1023] |
|  |  |  | *B. occidentalis* | 7647282.91 | [0.7, 7.88*1023] |
|  |  | *P. pulcherrima* | *B. appositus* | 7943274.56 | [1.17, 7.66*1023] |
|  |  |  | *B. bifarius* | 7614369.74 | [1.07, 8.06*1023] |
|  |  |  | *B. californicus* | 8393693.34 | [1.76, 8.25*1023] |
|  |  |  | *B. flavifrons* | 7263516.22 | [0.66, 8.10*1023] |
|  |  |  | *B. occidentalis* | 7019599.36 | [0.34, 6.91*1023] |
|  |  | *P. crocea* | *B. appositus* | 5585953.19 | [0.05, 6.90*1023] |
|  |  |  | *B. bifarius* | 6672814.13 | [0.36, 8.02*1023] |
|  |  |  | *B. californicus* | 5008801.99 | [0.03, 7.25*1023] |
|  |  |  | *B. flavifrons* | 5893228.2 | [0.07, 6.77*1023] |
| Foraging Path | Handling Time | *D. barbeyi* | *B. appositus* | 3.83 | [3.5, 4.19] |
|  |  |  | *B. californicus* | 3.96 | [3.36, 4.67] |
|  |  |  | *B. flavifrons* | 5.24 | [4.28, 6.35] |
|  |  |  | *B. nevadensis* | 3.24 | [2.92, 3.58] |
|  |  |  | *B. occidentalis* | 7.05 | [4.1, 11.42] |
|  |  | *E. speciosus* | *B. appositus* | 16.48 | [4.31, 32.23] |
|  |  |  | *B. bifarius* | 6.59 | [4.13, 8.78] |
|  |  |  | *B. californicus* | 4.1 | [0.46, 21.8] |
|  |  | *H. quinquenervis* | *B. bifarius* | 20.25 | [9.07, 36.27] |
|  |  |  | *B. nevadensis* | 11.23 | [0.97, 93.94] |
|  |  |  | *B. occidentalis* | 15.6 | [1.23, 49.88] |
|  |  | *H. multiflora* | *B. appositus* | 5.26 | [1.85, 11.55] |
|  |  |  | *B. bifarius* | 16.34 | [2.14, 30.26] |
|  |  |  | *B. californicus* | 7.37 | [2.42, 18.17] |
|  |  | *Lupine spp.* | *B. bifarius* | 3.52 | [2.83, 4.01] |
|  |  |  | *B. californicus* | 2.32 | [1.77, 3.02] |
|  |  |  | *B. flavifrons* | 3.19 | [2.63, 3.84] |
|  |  |  | *B. nevadensis* | 4.52 | [2.11, 6.45] |
|  |  |  | *B. occidentalis* | 2.51 | [1.93, 3.24] |
|  |  | *P. pulcherrima* | *B. appositus* | 2.52 | [0.01, 3.1] |
|  |  |  | *B. bifarius* | 3.86 | [3.42, 4.32] |
|  |  |  | *B. californicus* | 4.08 | [3.48, 4.74] |
|  |  |  | *B. flavifrons* | 2.07 | [0.76, 4.55] |
|  |  |  | *B. occidentalis* | 8.23 | [2.01, 28.04] |
|  |  | *P. crocea* | *B. appositus* | 23.42 | [7.35, 57.46] |
|  |  |  | *B. bifarius* | 9.92 | [6.66, 14.43] |
|  |  |  | *B. californicus* | 10.36 | [2.57, 26.54] |
|  |  |  | *B. flavifrons* | 31.68 | [1.28, 101.14] |
|  | Attack Rate | *D. barbeyi* | *B. appositus* | 45.15 | [3.11, 2150908.95] |
|  |  |  | *B. californicus* | 77.14 | [4.77, 3136632.73] |
|  |  |  | *B. flavifrons* | 13.37 | [0.34, 1497854.06] |
|  |  |  | *B. nevadensis* | 2.58 | [0.43, 407375.44] |
|  |  |  | *B. occidentalis* | 2.02 | [0, 611033.13] |
|  |  | *E. speciosus* | *B. appositus* | 0.87 | [0.01, 375484.6] |
|  |  |  | *B. bifarius* | 0.16 | [0.04, 72053.39] |
|  |  |  | *B. californicus* | 0 | [0, 0] |
|  |  | *H. quinquenervis* | *B. bifarius* | 0.23 | [0.08, 16337.65] |
|  |  |  | *B. nevadensis* | 0.05 | [0, 52615.47] |
|  |  |  | *B. occidentalis* | 0.13 | [0.01, 220865.66] |
|  |  | *H. multiflora* | *B. appositus* | 2.06 | [0.01, 623138.08] |
|  |  |  | *B. bifarius* | 0.16 | [0.02, 69221.64] |
|  |  |  | *B. californicus* | 1.6 | [0, 542747.04] |
|  |  | *Lupine spp.* | *B. bifarius* | 1.39 | [0.04, 474119.42] |
|  |  |  | *B. californicus* | 4.06 | [0.05, 866452.68] |
|  |  |  | *B. flavifrons* | 4 | [0.05, 866339.14] |
|  |  |  | *B. nevadensis* | 0.47 | [0, 316482.42] |
|  |  |  | *B. occidentalis* | 4.39 | [0.05, 876368.78] |
|  |  | *P. pulcherrima* | *B. appositus* | 1.06 | [0, 426904.36] |
|  |  |  | *B. bifarius* | 0.46 | [0.12, 9250.29] |
|  |  |  | *B. californicus* | 6.74 | [0.12, 1104334.78] |
|  |  |  | *B. flavifrons* | 0.01 | [0, 1355.79] |
|  |  |  | *B. occidentalis* | 1.43 | [0, 485291.4] |
|  |  | *P. crocea* | *B. appositus* | 19.11 | [0.42, 1729418.61] |
|  |  |  | *B. bifarius* | 0.49 | [0.18, 3810.56] |
|  |  |  | *B. californicus* | 1.35 | [0.21, 254017.71] |
|  |  |  | *B. flavifrons* | 0.16 | [0.02, 189025.19] |

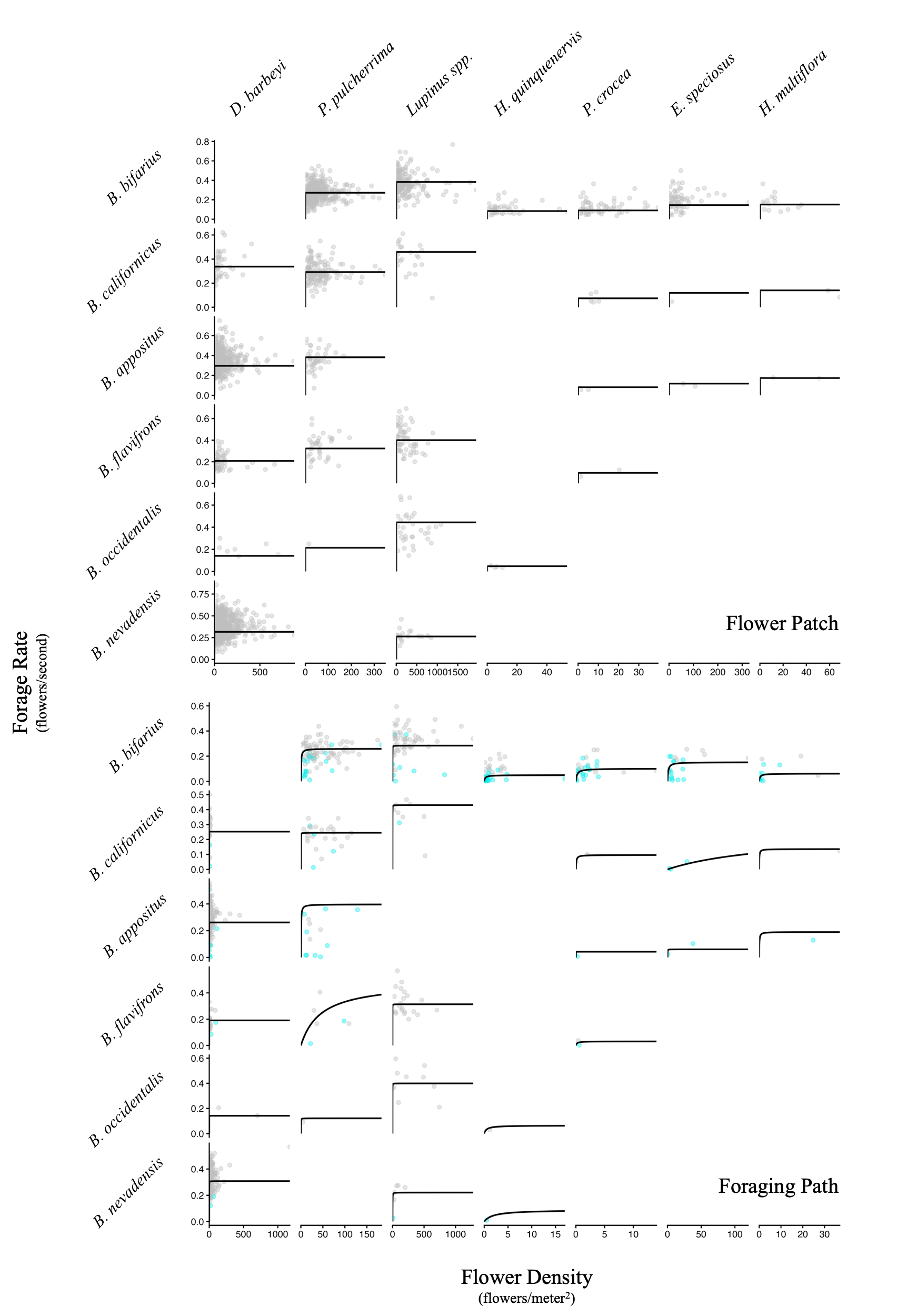

**SI Figure 5:** Type II functional responses of per-bumble bee foraging rates with respect to flower density for each plant-bumble bee species pair at the flower-patch and foraging-path scale. Blue points represent paths in which the bumble bee visited multiple plant species due to sampling.

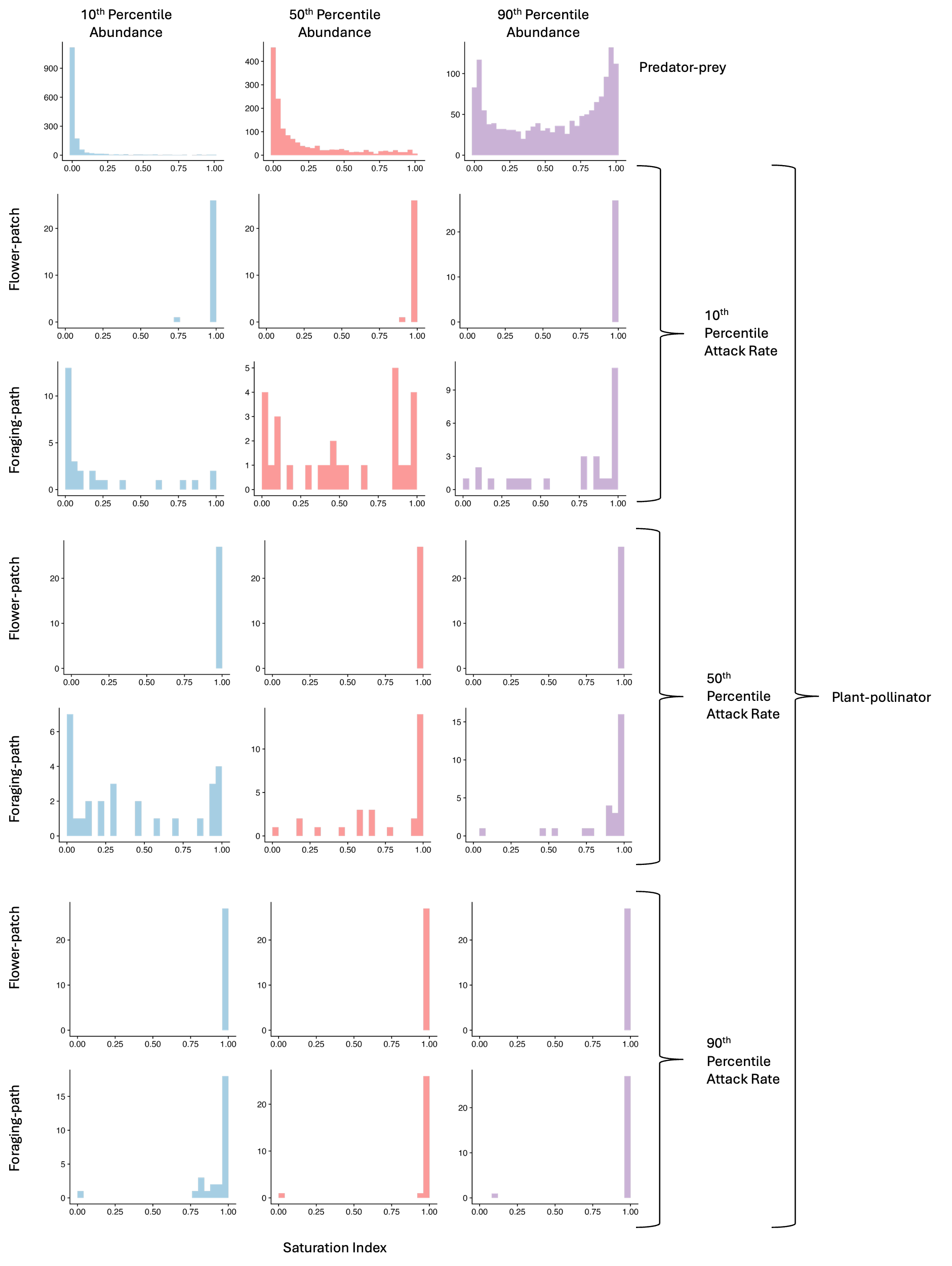

**SI Figure 6:** Histogram of saturation indices calculated for predator-prey interactions (Coblentz et al 2023) and plant-pollinator interactions. Prey density was estimated using the 10^th^, 50^th^, and 90^th^ posterior percentiles from a mass-abundance scaling model. The saturation index for predator-prey interactions was then calculated using attack rate and handling time estimates from the FoRAGE database. Flower density was estimated at the 10^th^, 50^th^, and 90^th^ percentiles of observed flower densities (Eq. 1, 2) at the flower patch and foraging path scales. The saturation index for plant-pollinator interactions was then calculated using median posterior handling time and the 10^th^, 50^th^, and 90^th^ posterior percentiles of attack rate (Eq. 4-6).

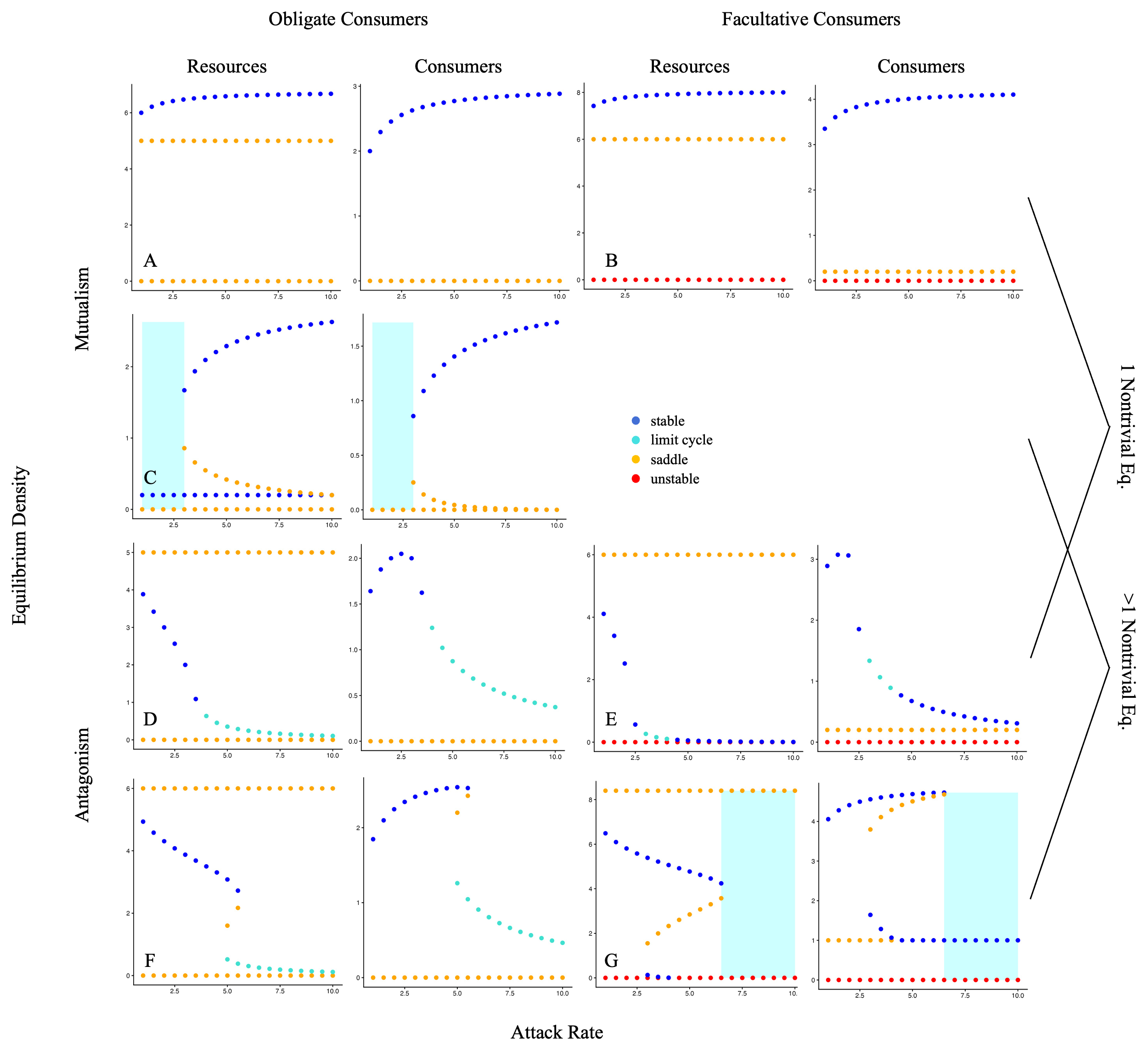

**SI Figure 7:** Bifurcation diagrams showing the effect of increasing attack rate on the equilibrium density of resources (columns 1,3) and consumers (columns 2,4) in a mutualism model (rows 1,2) and antagonism model (rows 3,4) when consumers are obligate (columns 1,2) or facultative (columns 3,4). For an even comparison, all models have facultative resources (meaning their intrinsic growth rate is positive) given that obligate resources cannot exist in the antagonism model. This figure also includes cases in which the system has one (rows 1,3) or more than one (rows 2,4) nontrivial equilibria for some values of attack rate; more than one nontrivial equilibria is not possible for facultative consumers in the mutualism model. Point colors represent the nature of the equilibrium as: stable (dark blue), limit cycle (light blue), saddle (orange), or unstable (red). Shaded regions represent values of attack rate for which no nontrivial equilibria are present. Across all mutualisms models, increasing attack rate increases the stable equilibrium densities of resources and consumers and, when it occurs, decreases the nontrivial saddle equilibrium densities of resources and consumers. Across all antagonism models, increasing attack rate decreases the stable or limit cycle equilibrium densities of resources, first increases then decreases the stable or limit cycle equilibrium densities of consumers, and, when it occurs, increases the nontrivial saddle equilibrium densities of resources and consumers. When consumers are obligate, increasing attack rate also shifts stable equilibriums to limit cycles irreversibly. Finally, increasing attack rate Parameters in this model include attack rate ($a)$, handling time ($h)$, conversion efficiency ($v),$ intrinsic growth rate ($r)$, and self-limitation ($s)$; consumer parameters are subscripted $C$ while resource parameters are subscripted $R$. Parameter values across all plots are: $h=0.5, {v_{C}=1, v_{R}=1, s}_{C}=0.5, s_{R}=0.5$. Parameter values for A and D plots are: $r_{C}=-0.5, r_{R}=2.5$, for B and E plots are: $r_{C}=0.1, r_{R}=3$, for C plots are: $r_{C}=-1, r_{R}=0.1$, for F plots are: $r_{C}=-0.5, r_{R}=3$, and for G plots are: $r_{C}=0.5, r_{R}=4.2.$

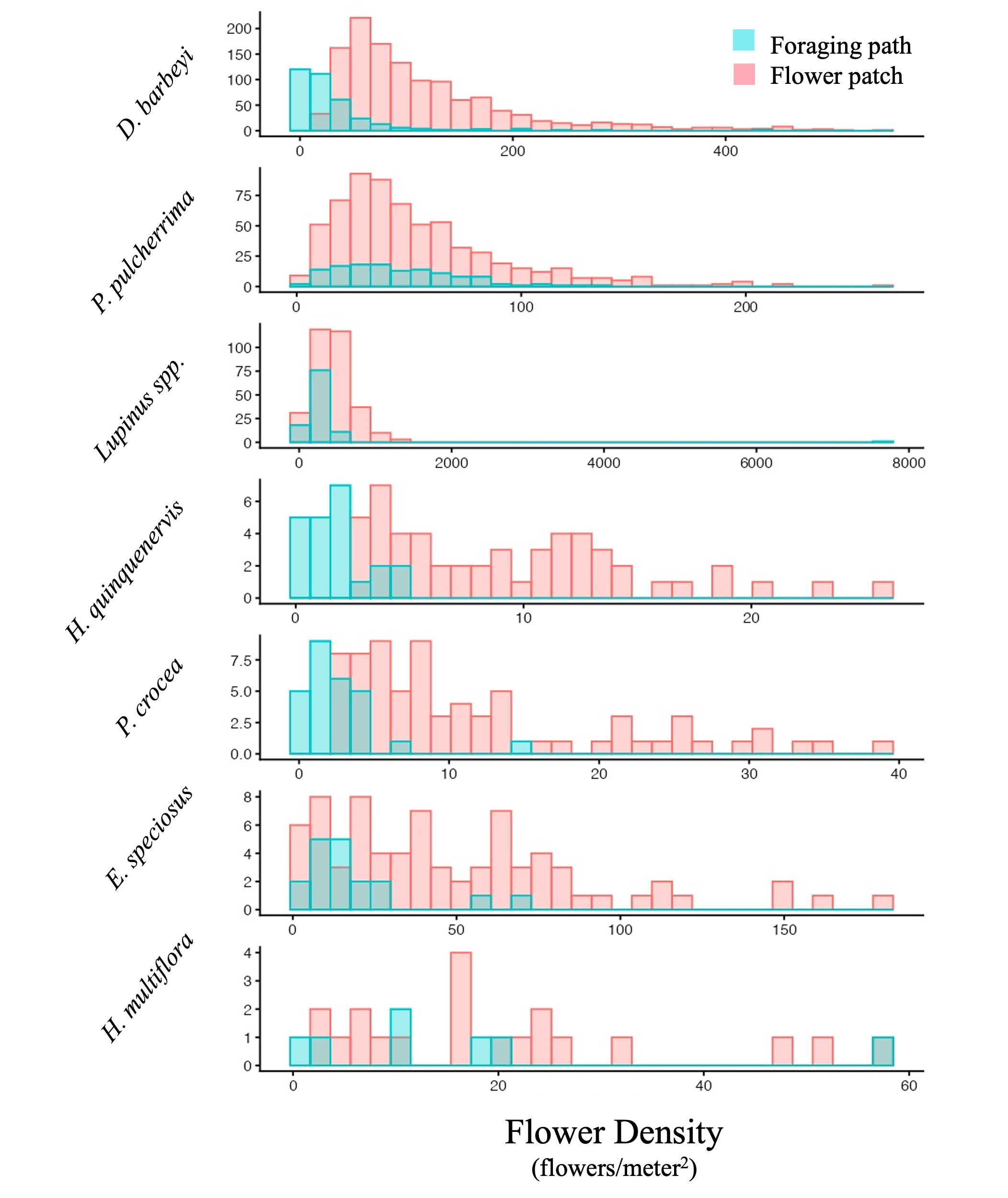

**SI Figure 8.** Histograms of flower density for each plant species at the flower-patch scale and the foraging-path scale. Flower densities were estimated from Eq. 1 and 2.

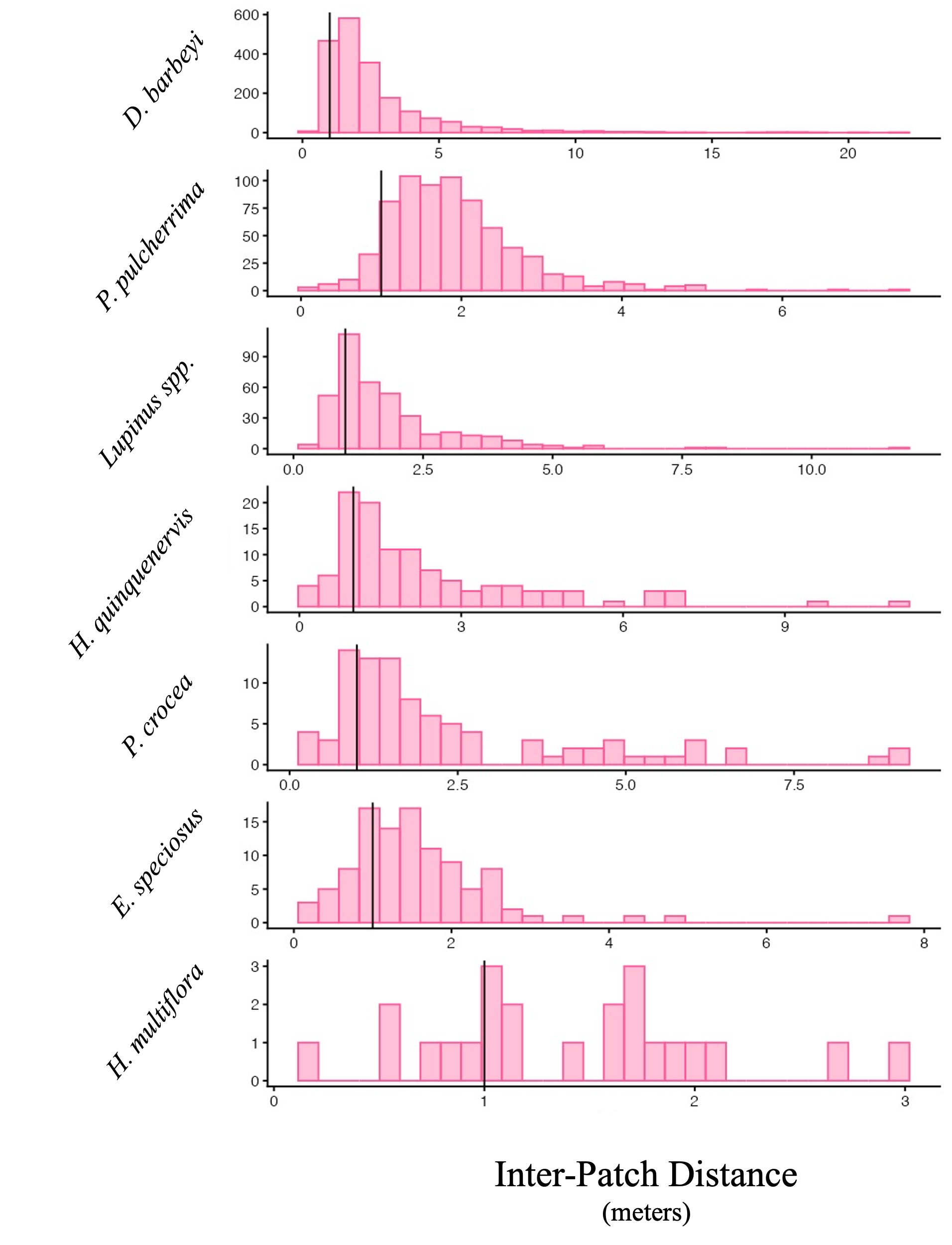

**SI Figure 9:** Histogram of bumblebee flight distances between flower patches for each plant species. Black vertical bars indicate distances of one meter which was used to define movement to a new patch when an exploratory flight was not taken.

**Literature Cited**

1.	Agisoft Metashape Professional. (2024).

2.	Tkachenko, M., Malyuk, M., Holmanyuk, A. & Liubimov, N. Label Studio: Data labeling software. (2020).

3.	Kirillov, A. *et al.* Segment Anything. in 4015–4026 (2023).

4.	Dwyer, B., Nelson, J. & Solawetz, J. E. Roboflow. (2024).

5.	Yasin, M. Balance Classes During YOLO Training Using a Weighted Dataloader. *Yasin’s Keep* https://y-t-g.github.io/tutorials/yolo-class-balancing/ (2024).

6.	How to Diagnose and Resolve Convergence Problems. *Stan* https://mc-stan.org/learn-stan/diagnostics-warnings.html.
